# ASTER – a light-sheet fluorescence imaging pipeline enabling functional registration and cellular mapping of intact mouse brains with specific reference to barrel cortex

**DOI:** 10.64898/2026.12.11.773261

**Authors:** Lana M. Smith, Albert Dominguez Mantes, Elaine Chuang, Nicolas Chiaruttini, Olivier Burri, Lorenzo Tala, Myriam Hamon, Axel Bisi, Pol Bech, Clara Delandre, Paola Biocchi, Zhiyan Liao, Bernard Schneider, Martin Weigert, Gioele La Manno, Sylvain Crochet, Carl C.H. Petersen

**Affiliations:** Laboratory of Sensory Processing, Faculty of Life Sciences, École Polytechnique Fédérale de Lausanne (EPFL), Lausanne, Switzerland; Laboratory of Brain Development and Biological Data Science, Faculty of Life Sciences, École Polytechnique Fédérale de Lausanne (EPFL), Lausanne, Switzerland; BioImaging and Optics Platform, Faculty of Life Sciences, École Polytechnique Fédérale de Lausanne (EPFL), Lausanne, Switzerland; Bertarelli Foundation Gene Therapy Platform, Faculty of Life Sciences, École Polytechnique Fédérale de Lausanne (EPFL), Geneva, Switzerland; Institute of Bioengineering, Faculty of Life Sciences, École Polytechnique Fédérale de Lausanne (EPFL), Lausanne, Switzerland; and Center for Scalable Data Analytics and Artificial Intelligence (ScaDS.AI), TU Dresden, Dresden, Germany

## Abstract

Tissue clearing and light-sheet fluorescence microscopy allow whole mouse brains to be imaged at cellular resolution, but turning the hundreds of gigabytes per brain into atlas-registered cell positions requires several steps. Here, we present ASTER, an end-to-end pipeline that stitches images of cleared brains, registers them to an atlas and detects labelled cells. We also developed a registration of widefield functional imaging data to the light-sheet volume by matching surface vasculature patterns between the two modalities, and a consistent local registration of barrel columns that refines the parcellation of the somatosensory cortex. Applied to Neuropixels probe tracks, this allowed responses to be mapped to single barrels. In established Cre driver lines, ASTER reproduced known distributions across the brain and within barrel columns. Finally, brain-wide activity mapping revealed behavior-dependent differences from the whole-brain scale down to single cortical columns. ASTER thus extends whole-brain light-sheet imaging to a wider range of experiments.

## Introduction

Behavior depends on interactions between many brain regions, and large-scale projects now map mesoscale connectivity^1,2^ and cell types^3,4^ across the entire mouse brain. Neuronal activity can be recorded across many areas, with Neuropixels probes sampling single neurons along their tracks through the brain^5,6^ and widefield functional imaging covering the dorsal cortex^7,8^, while immediate early gene mapping shows which neurons across the brain were active during a behavior^9,10^. Interpreting these data across individuals requires knowing where the cells, recording sites, or pixels lie within a common reference space^11,12^.

Tissue clearing combined with light-sheet fluorescence microscopy (LSFM) allows the intact mouse brain to be imaged at cellular resolution, and is now widely used to map labelled cells and to reconstruct electrode tracks after recordings^10,13,14^. Because each brain yields hundreds of gigabytes of tiled images, processing rather than acquisition limits the scale of these studies, and several tools exist for stitching, atlas registration and cell detection, including ClearMap^10,15^, BrainGlobe^16,17^, CUBIC-informatics^18,19^, NuMorph^20^, and D-LMBmap^21^. Each of these covers only part of the processing, so that going from raw tiles to atlas-registered cells still requires several programs run in sequence for each brain. Thus, there is an acute need for efficient and user-friendly end-to-end pipelines to process LSFM imaging data, making it feasible to use whole-brain LSFM for a wider range of applications.

Widefield calcium imaging records activity across the dorsal cortex at high temporal resolution, but which cortical area each pixel lies over is usually estimated by aligning the image to a standard atlas using skull landmarks or functional maps^7,8,22–24^. This alignment does not take the anatomy of the individual brain into account, and it gives area borders only at the cortical surface, whereas the imaged neurons may lie deeper. The brain of the same animal, imaged ex vivo after the experiment, contains this information. Orsolic et al.^25^ registered widefield images to each animal’s own brain by reconstructing the surface blood vessel pattern from serial two-photon tomography after imaging. However, serial two-photon tomography is much slower than clearing and light-sheet imaging, and to our knowledge there is currently no method to register widefield images to a cleared brain.

Whole-brain registration also limits how finely anatomy can be resolved, as many questions concern cortical layers or structures smaller than atlas areas. In the whisker somatosensory cortex, each barrel column processes input mainly from a single whisker^26,27^, so recording sites and neuronal distributions need to be assigned to individual columns that are only a couple of hundred micrometers wide. Whole-brain registration is mainly guided by the outline of the brain and by large internal structures, and its accuracy within a cortical area is less clear. The barrels themselves, however, are visible in the autofluorescence of cleared brains and could serve as landmarks for a local registration.

Here we present ASTER (Automatic Stitching of Transparent samples with spot Extraction and Registration), an end-to-end pipeline for light-sheet microscopy of iDISCO+-cleared whole brains that stitches the tiles, registers each brain to an atlas and detects cells. We demonstrate the versatility of the pipeline across a range of applications. First, we align widefield images to the light-sheet volume of the same mouse by matching the surface blood vessels, which are visible in both, so that each widefield pixel is assigned to the cortical areas of that animal’s own brain. Second, we register the barrel field locally by fitting an atlas barrel map to the barrels detected in each brain, which allows Neuropixels probe tracks and labelled cells to be assigned to single barrel columns. Combining whole brain and local registrations with a deep learning-based cell detection method that we benchmarked against widely used tools, we map inhibitory neuron types and layer-specific Cre driver lines across the whole brain and within barrel columns, recovering their known distributions. Finally, applied to TRAP2-based c-Fos activity labelling, ASTER detects condition-specific spatial cellular distributions both across the brain and in single barrel columns, including a lateralised increase in the stimulated C2 barrel column that was not detected at the level of the whole barrel cortex.

## Results

### ASTER converts raw light-sheet data into atlas-registered cell positions

Whole-brain light-sheet imaging of cleared mouse brains produces datasets of up to 200 GB per channel, acquired as many overlapping tiles (Figure 1A, B). Turning these into cell positions in a common reference space requires stitching, fusion, atlas registration and cell detection. Open-source tools exist for each of these steps, but they are usually run separately, each with its own installation, file formats and manual steps. This becomes complex to handle and time-consuming when many brains are processed. To streamline this, we developed ASTER (Automatic Stitching of Transparent samples with spot Extraction and Registration), a single pipeline that takes the raw tiles from the microscope as input and outputs fused volumes, atlas registrations and cell coordinates in atlas space.

**Figure 1.**
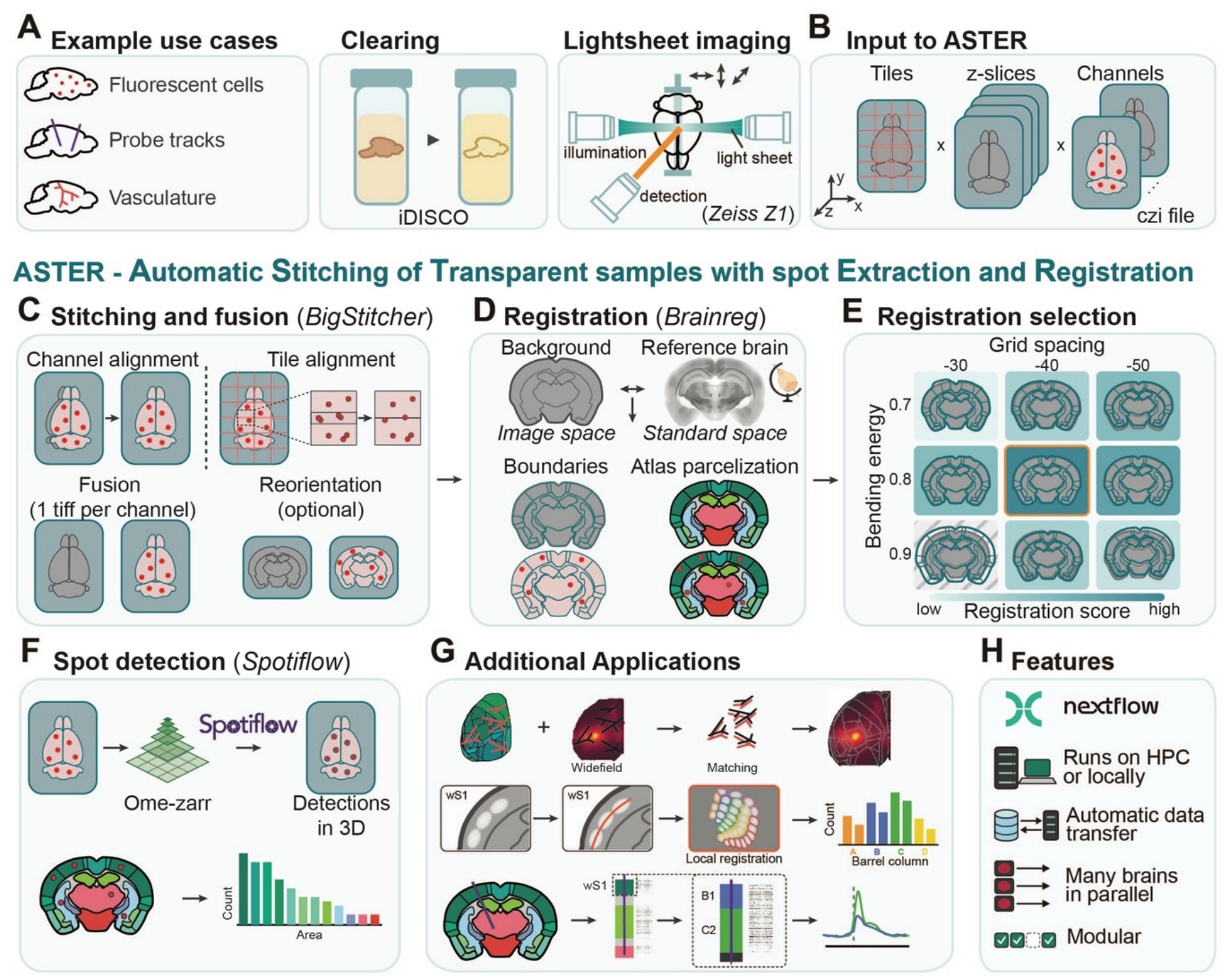
ASTER - Automatic Stitching of Transparent samples with spot Extraction and Registration. **A** Example use cases. Brains with fluorescently labelled cells, probe tracks or labelled vasculature are cleared with iDISCO and imaged on a Zeiss Lightsheet Z.1. **B** Input to ASTER. Each brain is imaged as tiles × z-slices × channels, giving one CZI file per brain. **C** Stitching and fusion (*BigStitcher*). Channels and tiles are aligned, fused into one TIFF stack per channel and, optionally, reoriented. **D** Registration (*Brainreg*). The atlas reference brain is registered to each sample’s autofluorescence channel, warping the atlas parcellation and region boundaries into sample space. The inverse transform was used to bring sample data into standard atlas space. **E** Registration selection. Each brain is registered over a grid of grid spacings and bending energy weights, each result is scored, and the best registration is selected automatically (orange outline). **F** Spot detection (*Spotiflow*). The signal channel is converted to a multiscale OME-Zarr and cells are detected in 3D with *Spotiflow*, and their positions are mapped to the atlas to give cell counts per brain area. **G** Additional applications built on the ASTER registrations. *Top*, widefield images are aligned to the light-sheet volume of the same mouse by matching blood vessel patterns, so that widefield responses can be assigned to atlas areas. *Middle*, the barrel field (wS1) is registered locally to the barrels visible in each brain, so that cells can be counted per barrel column. *Bottom*, Neuropixels probe tracks are assigned to barrel columns with the local barrel registration, relating the recorded activity to individual columns. **H** ASTER is built on *Nextflow*, runs on a high-performance computing cluster or locally, transfers data automatically, processes many brains in parallel, and is modular.

ASTER consists of four modules: stitching and fusion, atlas registration, registration evaluation, and cell detection. Stitching and fusion use BigStitcher^28^ to align channels and tiles and fuse them into one volume per channel (Figures 1C and S1). ASTER therefore accepts any file format that BigStitcher supports; in this study, the input was one CZI file per brain from a Zeiss Lightsheet Z1 microscope. The fused autofluorescence channel is then registered to the Perens LSFM mouse brain atlas^12^ using Brainreg^16,29,30^ (Figure 1D), over a sweep of registration parameters. The registration evaluation module scores every registration in the sweep and selects the best one (Figure 1E). Its transformation is applied to the signal channel, which brings every brain into a common coordinate space for group comparisons. Finally, the cell detection module finds cells in the signal channel with Spotiflow^31^, a deep learning spot detector, and maps their coordinates into atlas space using the selected registration (Figure 1F).

With an efficient pipeline from raw tiles to atlas space in place, we also used it for applications beyond whole-brain cell mapping (Figure 1G). First, we used it to register widefield calcium imaging to the light-sheet volume of the same mouse, by matching the surface blood vessels visible in both, so that widefield responses can be assigned to the cortical areas of that animal’s own brain. Second, we extended the registration with a local registration of the whisker-related barrel cortex (wS1, also termed SSp-bfd) to the barrels visible in each brain, which localizes cells more precisely and allows them to be counted per barrel column. Finally, we used the pipeline to reconstruct Neuropixels probe tracks, which, combined with the local barrel registration, can be assigned to individual barrel columns.

ASTER is built on Nextflow^32^, in which each processing step is defined by its inputs and outputs. From these, Nextflow works out which steps depend on which others and starts each step as soon as its inputs are ready (Figure 1H). As a result, brains are processed in parallel, independent analyses such as cell detection and atlas registration run at the same time on each brain, and a registration parameter sweep becomes one job per brain and parameter setting, without any extra code. The same pipeline can run on a single workstation or on a high-performance computing cluster, and data are transferred automatically between the storage server and the cluster. On a cluster, each brain is processed as an independent set of jobs, so that many brains can be processed in parallel. Each module is a separate Nextflow process that can be switched off with a single option, so modules can be skipped, replaced or added to fit an existing workflow. The user sets which modules run and their parameters, such as the reference atlas, the registration parameter sweep and the cell detection method, in a configuration file. We used different combinations of modules for the different experiments in this study (Figure S2). In the widefield and Neuropixels experiments, for example, we ran only stitching, fusion and registration.

### ASTER automatically selects the best registration from a parameter sweep

Accurate registration is essential for interpreting results in atlas space, but the best Brainreg parameters differ between samples. We found that varying two parameters, the grid spacing and the bending energy weight, captures most of this variability. ASTER therefore runs a sweep over these parameters for every brain and selects the best result automatically (Figure 2). Users set the values to test. By default, ASTER tests bending energy weights of 0.7, 0.8 and 0.9 and grid spacings of 30, 40 and 50 voxels, giving 9 registrations per brain (Figure 2A).

**Figure 2.**
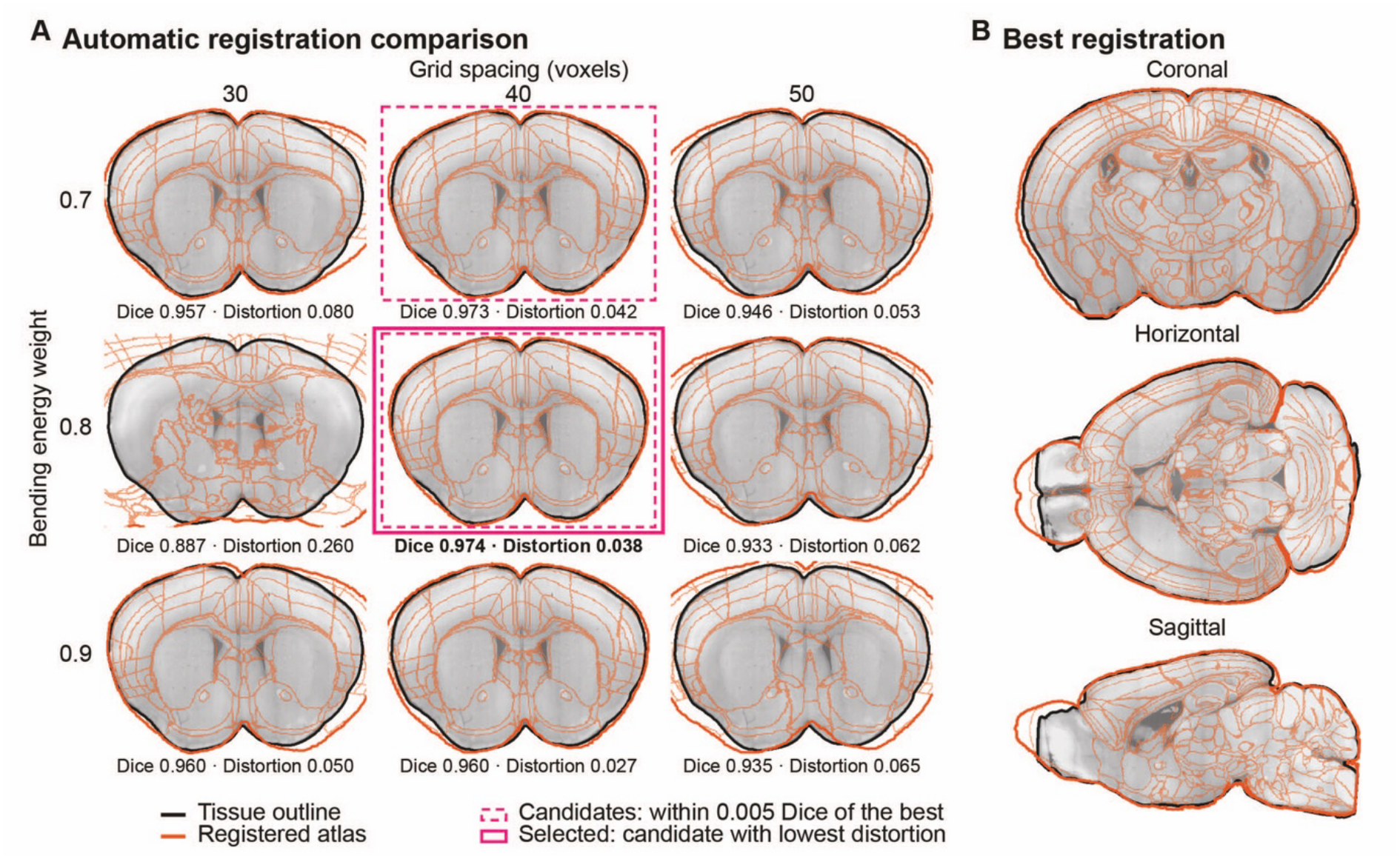
Per sample selection of best registration parameters. **A** Example brain registered to the Perens LSFM atlas (20 µm) with nine parameter settings: bending energy weight 0.7, 0.8 and 0.9 (rows) × control-point grid spacing 30, 40 and 50 voxels (columns). Each tile shows the autofluorescence channel, the brain outline segmentation (black) and registration (orange) between which a Dice score is computed. Between registrations with the best Dice scores (pink dashed box) we select the one with the least amount of distortion (pink box). **B** Coronal, Horizontal and Sagittal slice of the selected registration.

Each registration is scored with the Sørensen–Dice coefficient (an overlap similarity metric ranging from 0 to 1) between the segmented outline of the brain and the registered atlas (STAR Methods). The outline is segmented automatically from the autofluorescence channel, as all voxels more than 3 robust SDs above the background intensity. Several registrations often reach very similar Dice scores, so ASTER breaks ties by choosing the one with the lowest distortion, a measure of how unevenly the registration has deformed the atlas. Registrations with implausibly high distortion are discarded. In the example brain shown in Figure 2, the selected registration reached a Dice score of 0.974 with a distortion of 0.038 (Figure 2B).

### Widefield calcium imaging aligned to the 3D brain using vasculature

As a new application downstream of brain registration, we developed a tool to align widefield calcium imaging data to the reference brain atlas. Widefield calcium imaging records activity across the dorsal cortex, but interpreting it requires knowing which cortical area each pixel lies over. This is usually estimated by aligning the image to a standard atlas using skull landmarks or functional maps^7,8,22–24^. These do not take the anatomy of the individual brain into account. Here, we used the brain of the same animal, cleared and imaged with LSFM after the experiment, to map widefield images directly onto the atlas.

Surface blood vessels are visible both through the transparent skull during widefield imaging and in the LSFM autofluorescence volume, so they can serve as landmarks shared by the two modalities. From the registered light-sheet volume, we computed a two-dimensional view of the cortical surface and extracted its vessel network (Figure 3A). We extracted the vessel network of the widefield image in the same way (Figure 3B). We then found the affine transformation from light-sheet space to the widefield image that maximized the overlap of the two vessel maps (Figure 3C). Because the light-sheet volume is registered to the atlas with ASTER, each widefield pixel then receives an atlas area label and a position in atlas coordinates (Figure 3D).

**Figure 3.**
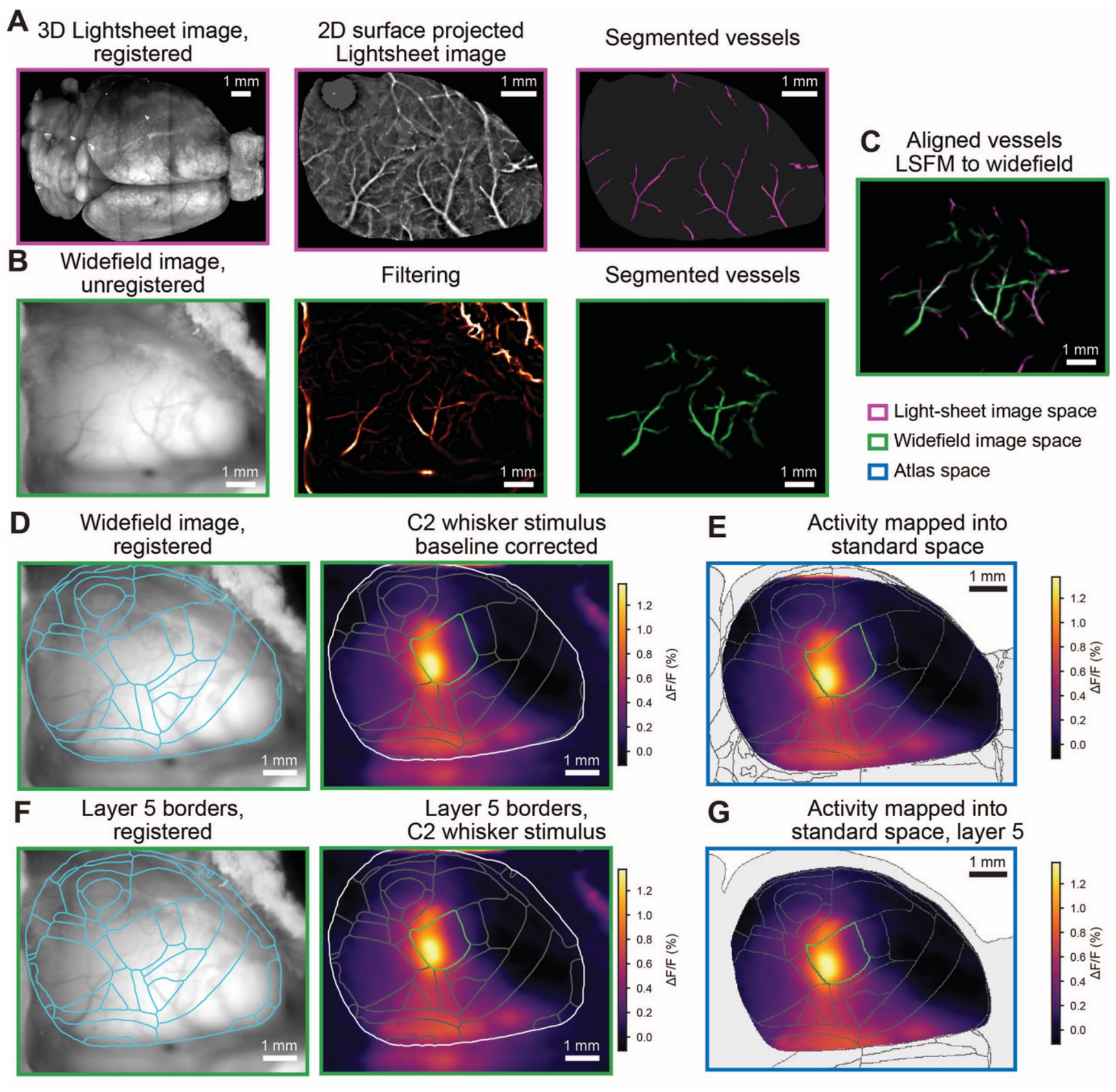
Registration of widefield images using blood vessel patterns. **A** Dorsal view of the ASTER processed and registered whole brain (left). 2D projection of the dorsal cortical surface with filtering for blood vessel segmentation (center). Segmented blood vessels from LSFM image (right). **B** Unregistered widefield field of view (left). Filtered widefield image for blood vessel segmentation (center). Segmented blood vessels from widefield image (right). **C** Blood vessels of the light-sheet image (magenta) aligned to those of the widefield image (green) by the fitted affine transform. **D** Atlas boundaries (cyan) transformed onto widefield image (left) and widefield C2 whisker-stimulus, baseline-corrected response activity (right) **E** Stimulus response activity in D transformed into standard Perens LSFM atlas space, shown on the atlas rotated by 30° to match widefield imaging tilt. **F, G** As (D) and (E), with the area borders taken at layer 5, where each widefield pixel’s camera ray reaches layer 5, instead of at the cortical surface. Box color around each figure indicates if images are in LSFM image space (pink), widefield image space (green) or standard Perens atlas space (blue).

To validate the alignment, we used a sensory response imaged in a mouse expressing the genetically-encoded calcium indicator jGCaMP8m^33^ that was not part of the fit. In the example mouse, deflection of the C2 whisker evoked a response whose peak fell within the barrel field, and 99% of the most strongly responding pixels (top 1%) lay in wS1 (Figure 3D). We then mapped the widefield response into atlas space (Figure 3E), where recordings from different mice can be compared and analyzed together with other atlas-registered data.

The area borders at the cortical surface need not be those of the neurons that are imaged. Indeed, in the example mouse, jGCaMP8m is expressed in a Cre-dependent manner in Rbp4-Cre mice by layer 5 neurons, and because the light-sheet volume carries the full 3D atlas, we could take the area assignment at layer 5 instead. We viewed the light-sheet volume tilted as under the camera during in vivo imaging and, for each pixel, followed the line straight down from the surface to layer 5 and took the area there (Figure 3F). These borders were shifted by a median of 84 µm from the surface borders, and all of the top 1% of responding pixels lay in wS1 (Figure 3G). The depth at which areas are assigned could therefore change the interpretation of some results, although at least part of the signal of layer 5 neurons likely comes from their apical dendrites near the surface.

### A local registration of the barrel field resolves single barrel columns

Whole-brain registration aligns the atlas well at the level of brain regions, but its accuracy within a region is less clear. The whisker barrel cortex (wS1) allows this to be tested, because the barrels are visible in the autofluorescence channel as bright patches in L4 (Figure 4A), and the bottom of the barrels marks the border between L4 and L5^26,34^. We detected the barrel bottom along the columns of the barrel field and compared it with the L4/L5 border of the registered atlas (Figure 4B; STAR Methods). In 100 hemispheres from 50 mice, the atlas border lay a median of 135 µm below the barrel bottom (Figure 4C). The pia, in contrast, was aligned to within a median of 20 µm (Figure S3A). Whole-brain registration therefore matched the outline of the brain but not the layers within the cortex.

**Figure 4.**
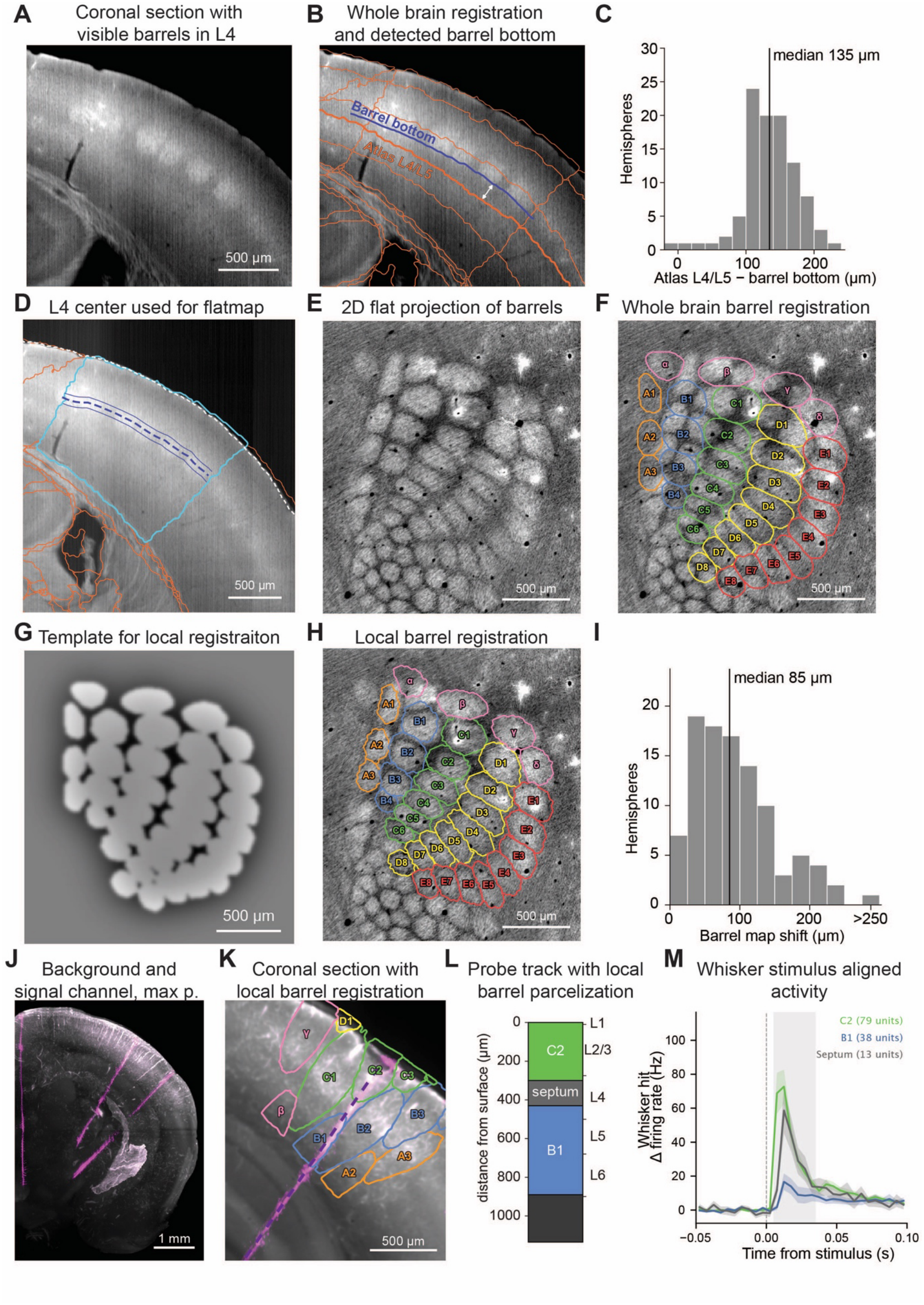
Local registration of the barrel field assigns brains and probe tracks to single barrel columns. **A** Coronal section of the barrel cortex in the autofluorescence channel (full resolution, averaged over 40 µm; example hemisphere). The barrels are visible as bright patches in L4. **B** The same section with the area borders of the whole-brain registration (orange), the atlas L4/L5 border (thick orange) and the barrel bottom detected in the image (thick blue). **C** Distance between the atlas L4/L5 border and the barrel bottom, per hemisphere (n = 100 hemispheres from 50 mice). Vertical line, median. **D** Coronal section with the region of cortex that is flattened (cyan) and the depth in L4 used for the flat projection (purple). **E** Flat projection of the L4, showing the barrels from above. **F** Barrel map as placed by the whole-brain registration, overlaid on (E). **G** Template of the atlas barrel map^35^ used for the local registration. **H** Barrel map after local registration, overlaid on (E). **I** Lateral shift of the barrel map center between the whole-brain and the local registration, per hemisphere (the same 100 hemispheres as in C). Vertical line, median. **J** Coronal maximum-intensity projection over the extent of the probe tracks in a mouse with Neuropixels recordings, autofluorescence (grey) and CM-DiI-labelled probe tracks (magenta). **K** Coronal section with the barrel columns of the local registration and the reconstructed probe track (dashed). **L** Barrel column assignment along the probe track in (K), as a function of distance from the brain surface, with cortical layers on the right. **M** Whisker stimulus evoked activity (Hit trials, baseline-subtracted) for units assigned to C2 (n = 79), B1 (n = 38) and the septum (n = 13)

To place cells and recording sites in individual barrel columns, we developed a local registration of the barrel field that uses the barrels themselves as landmarks. For each hemisphere, the cortex is flattened along its columns, and a section centered in L4 gives a top-down view in which the barrels are clearly visible (Figure 4D, E). The barrel map placed by the whole-brain registration did not match these barrels (Figures 4F and S3C). A template of the barrel map, annotated in the Allen CCFv3 from serial two-photon tomography data and drawn in a flatmap of the cortex^35^ (Figure 4G), is therefore fitted onto them, first by searching over scale, rotation and position, then by matching barrels one-to-one and warping the map onto them (Figure 4H). Because the flattening follows the cortical columns, the fitted map can be projected back into 3D (Figure S3D), so that each voxel is assigned to a barrel column and its depth is matched to the atlas using the pia, the barrel bottom, and the white matter as reference points (STAR Methods). Across the same 100 hemispheres, the local registration moved the barrel map laterally by a median of 85 µm relative to the whole-brain registration (Figure 4I), with the E row being shifted the most (Figure S3B).

Finally, we used the local registration to localize a Neuropixels probe^36^ in wS1 of a mouse performing a whisker detection task^37^. Probe tracks were labelled with CM-DiI (Figure 4J), and traced using BrainGlobe’s probe track segmentation tool^29^. Using the local barrel registration, the part of the track in wS1 was assigned to barrel columns (Figure 4K, Figure S3E). The example probe passed through C2 in the superficial layers, through a septum in L4 and into B1 in L5 and L6 (Figure 4L). Units assigned to the three parts of the track differed in their responses to the whisker stimulus on hit trials: C2 units responded most strongly, septum units slightly less, and B1 units only weakly (Figure 4M; n = 79, 13 and 38 units). The local registration thus allows each recording site to be related to the barrel column that it lies in, and so to the whisker map in wS1.

### Cell detection via a deep learning-based algorithm

Cell detection in whole-brain LSFM data is challenging because cell appearance varies widely between brain regions and labelling strategies. Even when the cell-labelling is restricted to the nuclei, as in our case, cells range from sparse, bright nuclei to densely packed populations on a variable background and are imaged with anisotropic resolution (Figure 5A). ASTER detects labelled cell-nuclei with Spotiflow^31^, a deep-learning spot detector that we trained on whole-brain light-sheet data. The training set contained 129 annotated volumes from 11 mice, with 16,194 cells in total (Figure 5C).

**Figure 5.**
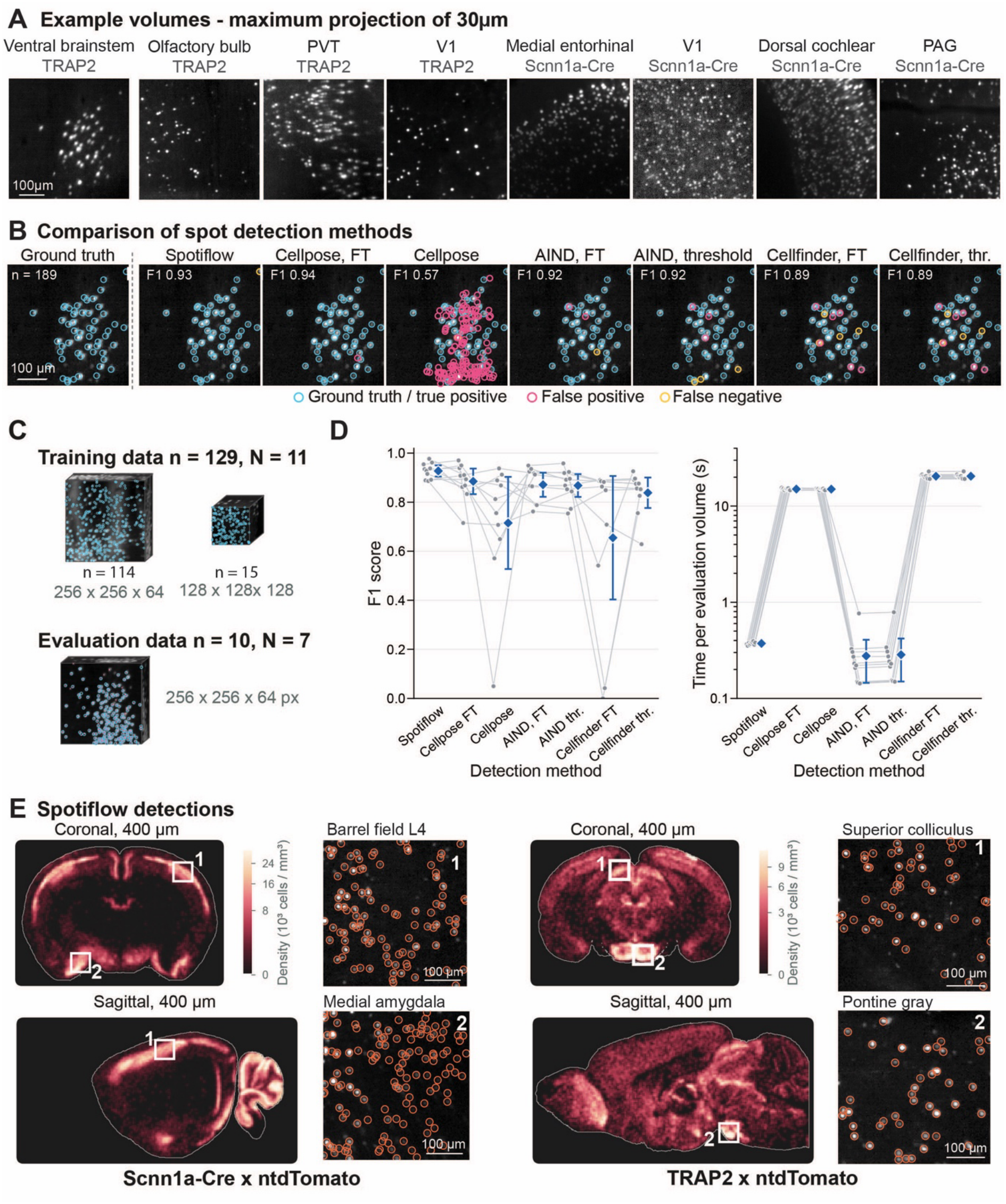
Spotiflow, an accurate and fast whole-brain cell detection algorithm. **A** Example maximum-intensity projections (30 µm) of the signal channel from different brain regions in TRAP2 × LSL-ntdTomato and Scnn1a-Cre × LSL-ntdTomato mice. **B** One evaluation volume (first example from A) analyzed with each detection method. Circles mark true positives (blue), false positives (magenta) and false negatives (yellow). F1 scores are computed over the whole 3D volume. FT, fine-tuned on our training data; thr., detection threshold tuned on the validation data. **C** Training and evaluation data. Spotiflow was trained from scratch on 129 annotated volumes from 11 TRAP2 × LSL-ntdTomato mice: 114 volumes of 256 × 256 × 64 voxels and 15 of 128 × 128 × 128 voxels (16,194 cells). A further 10 volumes of 256 × 256 × 64 voxels were annotated as an independent evaluation set from a separate set of mice. **D** F1 score (left) and processing time per evaluation volume (right; log scale) for each method. Predictions were matched one-to-one to the annotations (Hungarian matching; true positive within 3 voxels). Blue diamonds show the mean and error bars the 95% CI. Mean F1: Spotiflow 0.93, Cellpose FT 0.88, Cellpose pretrained 0.72, AIND FT 0.87, AIND thr. 0.87, Cellfinder FT 0.66, Cellfinder thr. 0.84. Mean time per volume: Spotiflow 0.37 s, AIND 0.28 s, Cellpose 15 s, Cellfinder 20.5 s. Time is measured from the volume in memory to cell coordinates, on one NVIDIA H100 GPU with 16 CPU cores, after a warm-up run. **E** Spotiflow detections in whole brains of a Scnn1a-Cre × LSL-ntdTomato mouse (left) and a TRAP2 × LSL-ntdTomato mouse (right). Cell density is shown in 400 µm thick coronal and sagittal slabs in the Perens atlas space (Gaussian smoothing, σ = 30 µm). The numbered boxes mark the zooms on the right: barrel field L4 and medial amygdala (Scnn1a-Cre); superior colliculus and pontine grey (TRAP2). The zooms show maximum-intensity projection (30 µm) of the signal channel with detections as orange circles.

To evaluate detection, we annotated 10 further volumes from 7 mice not used for training (1,268 cells). They were annotated from scratch and included brains with a different labelling strategy (Figure 5C). We compared Spotiflow with widely used detection methods: Cellpose^38^, the Allen Institute (AIND) cell detection pipeline^39^ and Cellfinder^17^, each in its pretrained form and after fine-tuning or threshold tuning on our data (Figures 5B, 5D, and S4A).

Spotiflow reached the highest accuracy (mean F1 = 0.93). It was significantly more accurate than AIND (0.87), Cellfinder (0.84) and pretrained Cellpose (0.72) (paired Wilcoxon tests, p < 0.01), and comparable to fine-tuned Cellpose (0.88; p = 0.23). Fine-tuning made Cellfinder worse on the new mice (F1 0.66), because its classifier overfit to the training mice and rejected many true cells. Compared with the best-performing alternatives, Spotiflow detected a similar proportion of annotated cells (recall 0.95 versus 0.89–0.98) but produced fewer false positives (precision 0.91 versus 0.79–0.83; Figure S4B). It was also the most consistent method, with F1 ≥ 0.89 on every volume, whereas every other method fell below 0.8 on at least one volume (Figure 5D; Figure S4C).

Spotiflow processed an evaluation volume in 0.37 s: about 40 times faster than Cellpose (15 s), 55 times faster than Cellfinder (20 s) and comparable to AIND (0.28 s on average). Because Spotiflow predicts all spots in a single pass over the volume, its processing time was nearly independent of the number of cells (0.35–0.39 s per volume). AIND instead classifies each candidate spot separately, so its processing time scaled with the number of cells (0.14–0.77 s; Spearman ρ = 0.99), which explains its larger spread in Figure 5D.

Applied to whole brains, Spotiflow produced cell maps that reflect the expected labelling patterns (Figure 5E). In a Scnn1a-Cre mouse crossed with a Cre-dependent nuclear tdTomato reporter mouse (LSL-ntdTomato mouse), detected cells were concentrated in layer 4 of the barrel field and other expected regions, including the cerebellar cortex, the medial amygdala and the medial entorhinal cortex^40^. In a TRAP2 × LSL-ntdTomato mouse, they were distributed throughout the brain. Zoomed views show accurate detection in both sparse and dense regions.

### Cell maps reproduce the known distributions of inhibitory and layer-specific neuron types

To test whether the cell maps produced with ASTER are accurate, we compared them with the known distributions of three classes of inhibitory neurons. We imaged whole brains from PV-Cre, SST-Cre and VIP-Cre mice crossed with the LSL-ntdTomato Cre-reporter mice (n = 3 mice per line) and mapped the detected cells to the atlas (Figure 6A). For each brain region, we compared the cell density with that reported for the same Cre lines by Kim et al. (2017)^41^, who imaged whole brains with serial two-photon tomography. Regional densities were well correlated (Figure 6B, Spearman ρ = 0.77 for PV, 0.71 for SST and 0.90 for VIP, over 432–452 regions). Agreement was highest in the isocortex and the hippocampal formation and lowest in the thalamus and hypothalamus (Figure S5A).

**Figure 6.**
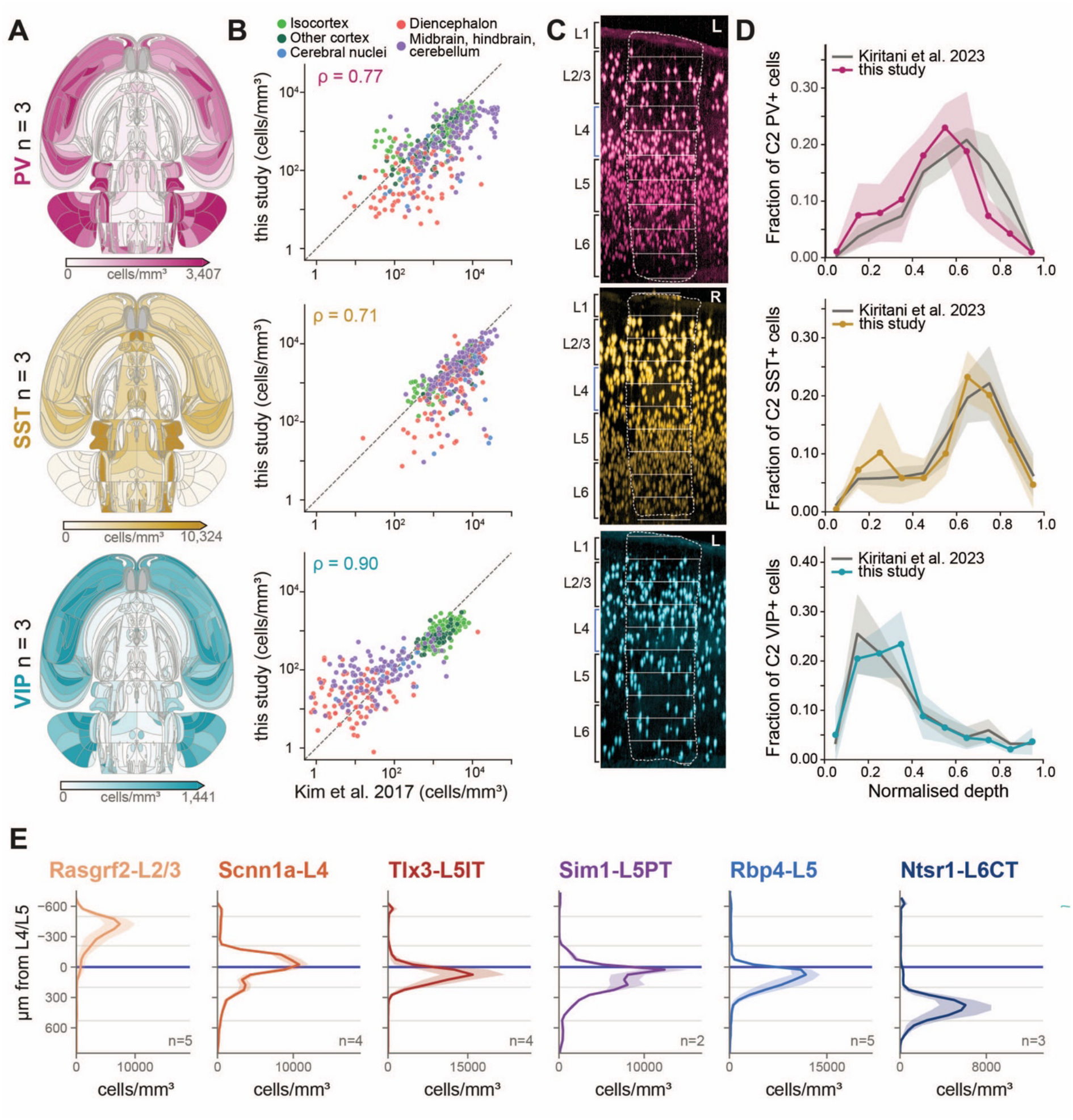
ASTER recovers the brain-wide and laminar distributions of PV, SST and VIP inhibitory neurons. **A** Cell density of PV-Cre, SST-Cre and VIP-Cre mice crossed with LSL-ntdTomato Cre-reporter mice, mapped onto a Swanson flatmap of the brain. The olfactory bulbs are not included in analysis. **B** Regional cell density in this study against that of Kim et al. (2017). Each dot is a brain region, colored by major division. The dashed line shows identity. ρ is Spearman’s correlation over all regions with non-zero density in both studies: PV, 447 regions; SST, 452; VIP, 432. **C** Example C2 barrel columns. Each image is a maximum-intensity projection of the signal channel through the whole C2 column. The dashed line outlines C2 from the local barrel registration. White lines divide the cortex into the ten depth bins used in (D). The brackets show the cortical layers as detected in the autofluorescence channel. **D** Depth distribution of the labelled cells in the C2 column: the fraction of each column’s cells per bin of normalized depth (pia 0, white matter 1). Depth is measured in each brain’s own image, as the distance from the pia divided by the local cortical thickness. Coloured lines show this study (PV and VIP, n = 4 hemispheres; SST, n = 6 hemispheres; 3 mice per line). Grey lines show Kiritani et al. (2023) (PV, n = 4 mice; SST and VIP, n = 3 mice). Lines show the mean and shading the SD. **E** Distribution of layer-specific Cre lines with depth in the barrel field. Cell density as a function of depth relative to the barrel bottom (L4/L5 border, blue line), found in each column in the autofluorescence channel; negative values are towards the pia. Grey lines, atlas layer borders placed relative to the barrel bottom. Density in 50 µm bins, both hemispheres pooled; line and shading, mean ± SEM over mice (Rasgrf2-L2/3, n = 5 mice; Scnn1a-L4, n = 4; Tlx3-L5IT, n = 4; Sim1-L5PT, n = 2; Rbp4-L5, n = 5; Ntsr1-L6CT, n = 3).

Absolute cell numbers depend on how brains are imaged and cells are counted, so we compared our counts with two reference datasets (Figure S5B). Negwer et al. (2023)^42^ imaged PV-Cre and SST-Cre brains by light-sheet microscopy after iDISCO+ clearing and immunolabelling, as in this study. Summed over the fore- and midbrain, our counts per hemisphere were similar to theirs for PV (96%) and higher for SST (214%). Kim et al. (2017) instead imaged H2B-GFP-labelled nuclei by serial two-photon tomography. Our counts were 42% of theirs for PV and 55% for SST, and 46% for VIP in the isocortex.

We then asked whether the cells are also placed in the correct cortical layers, using the C2 barrel column as a reference. With the barrel-specific registration (Figure 4), we extracted the C2 column of each hemisphere with labelling (Figure 6C) and measured the depth of every cell in it relative to that brain’s own pia and white matter. PV neurons were most frequent in L4 and upper L5, SST neurons in L5 and VIP neurons in L2/3 (Figure 6D), matching the distributions reported in the C2 column by Kiritani et al. (2023)^43^ (Pearson r over ten depth bins: 0.82 for PV, 0.94 for SST and 0.93 for VIP). In the barrel field as a whole, the laminar distribution of each class also matched that of Kim et al. (2017), and, as across the brain, our counts were similar to or higher than those of Negwer et al. (2023) and lower than those of Kim et al. (2017) (Figure S5C).

We also mapped six Cre driver lines whose expression is restricted to specific cortical layers and projection classes: Rasgrf2-L2/3 (n = 5 mice), Scnn1a-L4 (n = 4), Tlx3-L5IT (n = 4), Sim1-L5PT (n = 2), Rbp4-L5 (n = 5) and Ntsr1-L6CT (n = 3). In the barrel field, we measured cell density as a function of depth relative to the barrel bottom, which marks the L4/L5 border and was found in each brain’s autofluorescence (Figure 6E). Each line peaked in its expected layer. Rasgrf2-L2/3 neurons peaked 431 ± 49 µm above the L4/L5 border (mean ± SD over mice), Scnn1a-L4 neurons 29 ± 14 µm above the L4/L5 border, Tlx3-L5IT neurons 40 ± 59 µm below the L4/L5 border, Sim1-L5PT neurons 31 ± 1 µm below the L4/L5 border, and Rbp4-L5 neurons 77 ± 36 µm below the L4/L5 border, and Ntsr1-L6CT neurons 380 ± 36 µm below the L4/L5 border. Laminar positions measured from the barrel bottom therefore placed each line in its expected layer.

### Brain-wide c-Fos mapping reveals behavior-specific activity

To show how ASTER can be used to map brain-wide activity, we labelled active neurons with TRAP2^44^ in three groups of TRAP2 × LSL-ntdTomato mice (Figure 7A). All mice were implanted with a head post and habituated to head fixation, so that implantation, handling and restraint were identical across groups. Twenty-four hours before TRAP2-labelling, water was removed for one group (Thirst), and in a second group all whiskers on the right side except C2 were trimmed (Whisker). On the labelling day, all mice were head-fixed, and the spared C2 whisker of Whisker mice was stimulated. TRAP2-labelling was induced by an injection of 4-hydroxytamoxifen immediately after the session. Control mice went through the same procedure without water removal, trimming or stimulation. Total numbers of labelled cells did not differ between groups (one-way ANOVA, p = 0.24; Figure 7B). Group-mean density maps showed broadly similar brain-wide patterns, but also suggested potential local differences: with an apparent hotspot in the contralateral barrel cortex of Whisker mice and increased labelling appearing in the median preoptic nucleus of Thirst mice (Figures 7C and S6A).

**Figure 7.**
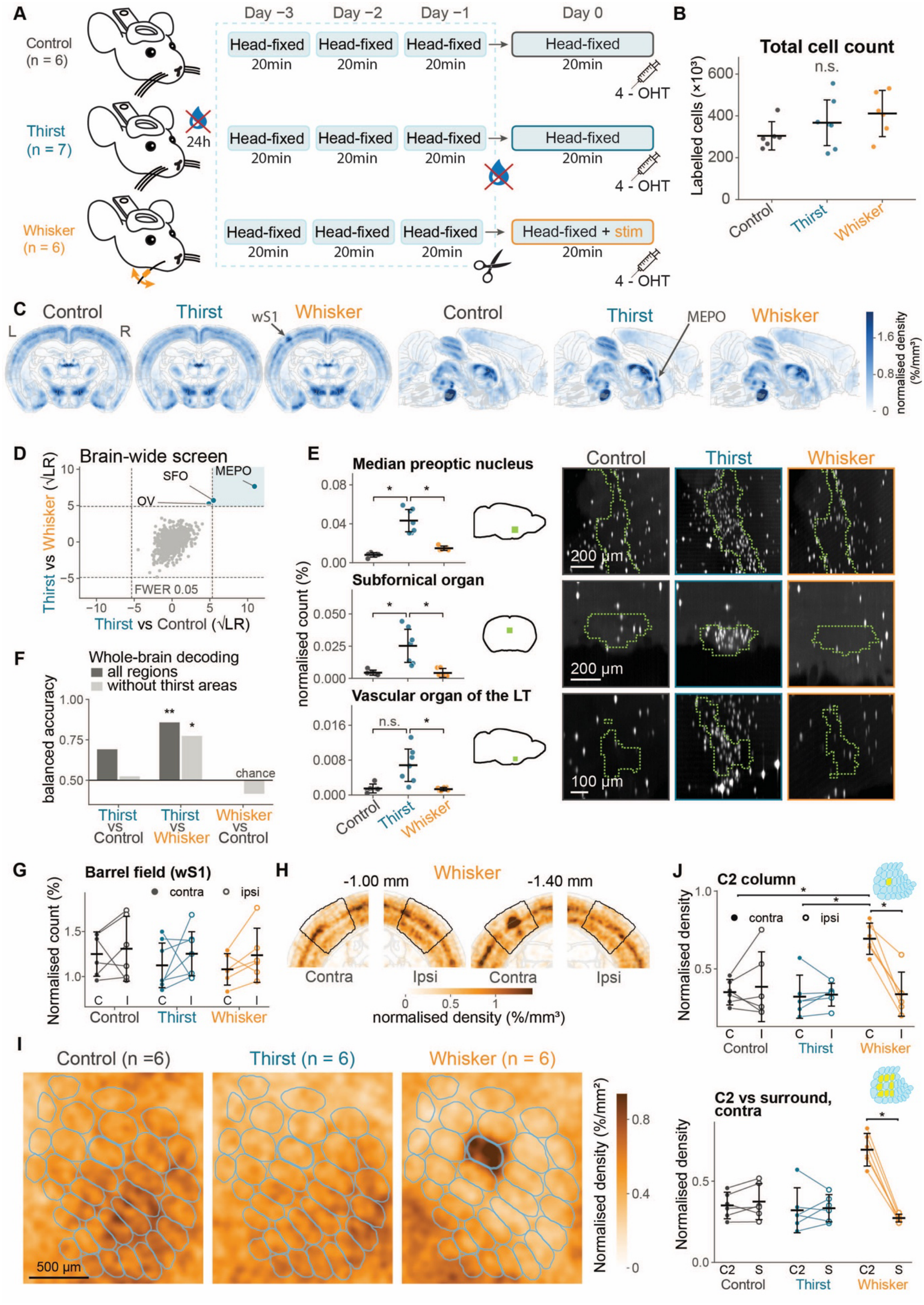
Whole-brain TRAP2 mapping detects activity changes at scales ranging from brain-wide screens down to individual cortical columns. **A** Experimental groups and schedule. Implanted TRAP2 × LSL-ntdTomato mice head-fixed for 20 min on three consecutive days. After the session on day −1, the water bottle was removed from the Thirst group, and all right whiskers except the C2 whisker were trimmed in the Whisker group. On day 0, all mice were head-fixed for 20 min and in Whisker mice the right C2 whisker was stimulated. 4-OHT was injected right after the day 0 session, and the brains were collected 8 days later. Control, n = 6 mice; Thirst, n = 7; Whisker, n = 6. **B** Total labelled cells per brain (one-way ANOVA, p = 0.24). Dots, mice; black line and bars, group mean and 95% CI **C** Group-mean c-Fos density in a coronal section (bregma −1.34 mm) and the midline sagittal section, normalized to each brain’s total labelled cells. **D** Brain-wide screen of 690 grey-matter regions with a negative-binomial count model (offset, log of each brain’s total labelled cells). Each dot is one region, plotted by its signed root likelihood-ratio statistic (√LR) for Thirst vs Control (x) and Thirst vs Whisker (y). Dashed lines, brain-wide family-wise error (FWER) threshold at α = 0.05 for each contrast. E *Left*, Normalized count in Median preoptic nucleus (MEPO), Subfornical organ (SFO) and Vascular organ of the LT (OV). Stars, FWER-corrected p from D (MEPO: Thirst vs Control p = 0.0006, Thirst vs Whisker p = 0.0006; SFO: p = 0.043 and p = 0.012; OV: p = 0.13 and p = 0.024). *Right*, Example maximum intensity projections of MEPO, SFO and OV with dashed line indicating the atlas registered area outline. **F** Leave-one-mouse-out decoding of group from the regional c-Fos pattern (L2-regularised logistic regression). Bars, balanced accuracy with all 689 regions (dark) and without MEPO, SFO, OV and the periventricular region (light): Thirst vs Control 0.69 (p = 0.087) and 0.52 (p = 0.34); Thirst vs Whisker 0.86 (p = 0.008) and 0.77 (p = 0.027); Whisker vs Control 0.50 (p = 0.39) and 0.42 (p = 0.57). p, exact permutation test over all relabellings of the mice. **G** Normalized count in the atlas barrel field (wS1), contralateral (filled) and ipsilateral (open) to the C2 whisker. (Paired t-test, contra vs ipsi: Control p = 0.64, Thirst p = 0.41, Whisker p = 0.13) **H** Whisker group-mean normalized density around wS1 (black outline) at bregma −1.00 and −1.40 mm **I** Group-average normalized density across the contralateral barrel field, in the flat L4 view of the barrel registration. Each mouse’s flattened barrel map was aligned to a common template on its barrel centers before averaging. Blue outlines, template barrels; thick outline, C2. n = 6 mice per group. **J** C2 barrel column from the barrel registration of each hemisphere (n = 6 mice per group). Normalized density (%/mm³): cells in the column as % of each brain’s labelled cells, divided by the column’s volume (mm³). *Top*, C2, contra (C) vs ipsi (I); mean ± 95% CI. Mixed ANOVA, group × hemisphere p < 0.001. Whisker: contra vs ipsi p = 0.005; contra vs Control p = 0.0004, vs Thirst p = 0.002 (Holm-corrected t-tests). *Bottom*, Contralateral C2 vs the eight surrounding columns (S). Whisker p = 0.0002, Control p = 0.59, Thirst p = 0.75 (paired t-test, Holm-corrected).

To identify regions whose activity differed between groups in an unbiased manner, we tested all 690 grey-matter regions with a count model, correcting for multiple comparisons across the whole brain by permutation (Figure 7D; Methods). Only three regions passed this threshold: the median preoptic nucleus (MEPO), the subfornical organ (SFO) and the vascular organ of the lamina terminalis (OV). These three nuclei of the lamina terminalis are known to sense thirst^44–47^. Comparing Whisker mice with the other two groups, no region differed from Control, and only these three regions differed from Thirst (Figure S6B). Labelling in MEPO and SFO was five to six times higher in thirsty mice than in controls (Figure 7E).

We next asked whether the groups could be distinguished from their brain-wide pattern of activity rather than from single regions. We trained a classifier on the labelling of all 689 regions and tested it on each mouse left out in turn (Figure 7F). Thirsty mice could be reliably separated from Whisker mice (balanced accuracy 0.86, p = 0.008), and less reliably from controls (0.69, p = 0.09). In contrast, Whisker and Control mice could not be distinguished (0.50, chance level). Removing the lamina terminalis regions (MEPO, SFO and OV) and the periventricular region reduced the separation of Thirst and Control mice to chance (0.52), showing that this difference was carried almost entirely by these few nuclei. Thirst and Whisker mice, however, remained distinguishable (0.77, p = 0.03), suggesting additional, more distributed differences between these two groups that are not individually strong enough to reach significance in the region-by-region screen.

Whisker trimming did not produce a significant asymmetry in the atlas-defined barrel field as a whole (p = 0.13; Figure 7G), although group-mean maps suggested a localized effect (Figure 7H). We therefore applied the barrel-specific registration to assign every cell in the barrel field to its barrel column (Figure 7I, Figure S6E). To compare columns of different sizes across brains with different overall labelling, we expressed the cells in each column as a percentage of the brain’s labelled cells per mm³ of column (normalized density). In Whisker mice, the normalized density in the C2 column was about twice as high in the contralateral as in the ipsilateral hemisphere, consistently in all six mice (Figure 7J). This lateralization was absent in Control and Thirst mice (group × hemisphere interaction, p < 0.001). Contralateral C2 density in Whisker mice was higher than in Control (p = 0.0004) and Thirst mice (p = 0.002), whereas ipsilateral C2 did not differ between groups. The effect was confined to C2: in the contralateral hemisphere of Whisker mice, normalized density in C2 was about 2.5 times that of the eight surrounding columns, in all six mice (p = 0.0002), but not in Control or Thirst mice (Figure 7J). The surrounding columns themselves did not differ between hemispheres or groups, and ipsilateral C2 was no denser than its surround in any group (Figure S6C). Within the contralateral C2 column, the increase was largest in L4 and also present in L5 (Figure S6D). Together, these results show that ASTER can detect activity changes at scales ranging from brain-wide screens down to individual cortical columns.

## Discussion

In this study, we developed ASTER, a pipeline that takes the raw tiles of light-sheet images of iDISCO+-cleared mouse brains to stitched volumes, atlas registrations and cell positions in atlas space in a single run (Figure 1) and used its registrations as the starting point for two further registrations. First, we aligned widefield calcium imaging to the light-sheet volume of the same mouse by matching the surface blood vessels, which assigned each widefield pixel to the cortical areas of that animal’s brain and allowed areas to be taken at the depth of the imaged neurons (Figure 3). Second, we found that whole-brain registration placed the atlas L4/L5 border about 135 µm below the bottom of the barrels, and we developed a local registration of the barrel field that fits the atlas barrel map to the barrels visible in each brain (Figure 4). With it, Neuropixels recording sites and labelled cells could be assigned to single barrel columns, layer-specific Cre lines peaked in their expected layers (Figure 6), and TRAP2 labelling revealed a lateralised increase in the stimulated C2 column that was not detected in the barrel field as a whole (Figure 7).

### Processing cohorts of whole brains

Each brain imaged in this study produced 350–450 GB of raw data, and the experiments in Figures 6 and 7 alone included 50 brains. At this scale, the time needed to process the data, and the manual work involved, set the size of an experiment as much as clearing and imaging do. Running stitching, registration and detection by hand for each brain means installing several tools, converting between file formats and checking intermediate results, so that a cohort can take weeks to process. ASTER replaces this with one command per cohort. Every brain in a cohort is processed with the same software versions and parameters, which are recorded in a single configuration file, so the analysis can easily be repeated.

Because ASTER is built from established tools (BigStitcher^28^, Brainreg^29^ and Spotiflow^31^) joined by Nextflow^32^, each module can be skipped, replaced or extended. For the widefield and Neuropixels experiments we ran only stitching and registration (Figure S2) and built the subsequent registrations on that output. A pipeline of this kind therefore serves as a common first step for a range of experiments, rather than being tied to one type of analysis. A similar end-to-end approach for aqueous-cleared brains imaged on SmartSPIM microscopes is proposed in 3D-MAESTRO^39^.

### Linking in vivo recordings to the anatomy of the same brain

With an efficient pipeline, light-sheet imaging becomes a practical addition to experiments whose main measurement is made in vivo. For widefield imaging, this means it no longer has to be assumed that cortical areas lie at the same position relative to the skull or to functional landmarks in every mouse. Matching the surface vessels instead aligns the widefield image to the anatomy of the individual brain. It needs no additional labelling, because the vessels are visible in the autofluorescence channel that is already used for registration, and no manually placed landmarks. Because the image is aligned to a 3D volume rather than to a 2D map, area borders can also be taken at the depth of the imaged neurons. The same vessel matching should apply to other recordings made through a cranial window in which surface vessels are visible, such as two-photon imaging.

### Registration within brain areas

The best registration parameters differed between brains, and inspecting a sweep of registrations by eye for every brain is impractical for large cohorts. We therefore implemented automatic selection, which scores each registration by its fit to the brain outline and by how much it distorts the atlas (Figure 2). This selects registrations that match the shape of the brain well, without manual input.

A good match to the brain outline, however, does not ensure that structures inside the brain are aligned. In the barrel cortex, the bottom of the barrels marks the L4/L5 border and is visible in the autofluorescence. Across 100 hemispheres, the registered atlas placed this border 135 µm too deep (Figure 4C). Laminar and columnar assignments based only on whole-brain registration, which are common in brain-wide studies, should therefore be interpreted with caution.

Where landmarks are visible within an area, a local registration can correct these errors. Fitting the atlas barrel map to the barrels of each brain placed one atlas barrel on each image barrel, and measuring depth from the detected barrel bottom placed each of six layer-specific Cre lines in its expected layer (Figure 6E). This allowed probe tracks, inhibitory neuron depth profiles and TRAP2 labelling to be assigned to single barrel columns (Figures 4, 6 and 7). In the TRAP2 experiment, the effect of whisker stimulation was significant in the C2 column but not in the atlas barrel field as a whole (Figure 7G–J), showing that analyses at the level of atlas areas can miss effects confined to small structures. The barrel field is unusual in having landmarks this clear. In other areas, laminar borders might be found from changes in autofluorescence or cell density, or from a nuclear counterstain, and used in the same way.

### Cell detection and cell counts

Even with accurate detection of the labelled nuclei, we found fewer cells than Kim et al. (2017), who imaged the same Cre lines by serial two-photon tomography: about half of their counts (42–55% in the fore- and midbrain), although regional densities were well correlated (Figure 6B, Figure S5). Our counts were similar to or higher than those of Negwer et al. (2023), who also used iDISCO+ immunolabelling and light-sheet microscopy (PV 96%, SST 214%). The difference therefore most likely lies in the iDISCO+ and light-sheet methodology rather than in detection. The largest difference was in the cerebellum of PV mice, where we found about a tenth of the cells reported by Kim et al. PV is expressed at high density in the cerebellum, and when the antigen is this dense, the antibody is likely depleted before it penetrates deep into the tissue, a known limitation of whole-mount immunolabelling with iDISCO. Absolute cell numbers should therefore be compared across methods with care, including across clearing methods and in regions with dense labelling they may be underestimated. Comparisons within one study, such as those in Figure 7, where each brain is normalized to its own total, are less affected.

### Limitations of the study

ASTER was tested extensively on CZI files from a Zeiss Lightsheet Z1 microscope. Other file formats that BigStitcher can read with tile positions in their metadata are supported but have not been tested. All brains in this study were cleared with iDISCO+ or a related solvent-based protocol, and the cell counts share the limitations of whole-mount immunolabelling, such as incomplete antibody penetration in densely labelled regions. The Spotiflow model was trained and evaluated on nuclear labelling, and other markers, such as cytoplasmic labels, will probably need additional annotations to retrain it. The registration score measures the fit to the brain outline and not alignment within the brain, so the selected registration should still be checked by eye, and laminar or sub-regional assignments need local landmarks. Because ASTER is modular, the user can easily adapt the existing pipeline to their experimental set up and add or replace modules if necessary for their use case. Finally, ASTER benefits most from a computing cluster, where brains are processed in parallel. It also runs on a single workstation, but processing steps are then sequential and spot detection without a GPU is much slower.

## Acknowledgments

We thank Marianne Nkosi and Lucie Tillard for help with clearing, imaging, surgery, and mouse breeding, and the members of the Petersen laboratory for helpful discussions. This work was supported by the Swiss National Science Foundation grants 310030_219343, TMAG-3_209271 and CRSII5_213528. AAV vector production was supported by the Bertarelli Foundation and by the Platform Seed Fund (EPFL).

## Author contributions

L.M.S., S.C., and C.C.H.P. conceptualized the study; L.M.S., P.Be., M.H., and A.B. performed the experiments; L.M.S. and E.C. obtained the Cre driver line data; L.M.S., N.C., O.B., L.T., and A.B. developed the pipeline; L.M.S. and A.D.M. adapted the spot detection, and M.W. and G.L.M. advised on it; L.M.S., P.Be., C.D., P.Bi., and Z.L. developed the widefield registration; B.S. made the AAV-PHP virus; L.M.S. analyzed the data and made the figures; L.M.S., S.C., and C.C.H.P. wrote the manuscript; all authors discussed and edited the manuscript; and S.C. and C.C.H.P. provided overall supervision.

## Declaration of interests

The authors declare no competing interests.

## Declaration of generative AI and AI-assisted

During the preparation of this work, the authors used Claude Opus 5.5 (Anthropic) in order to assist with code development, figure scripts, and language editing of the manuscript. After using this tool/service, the authors reviewed and edited the content as needed and take full responsibility for the content of the published article.

## STAR METHODS

## RESOURCE AVAILABILITY

### Lead contact

Further information and requests for resources and reagents should be directed to and will be fulfilled by the lead contact, Carl Petersen

### Materials availability

This study did not generate new unique reagents.

### Data and code availability

ASTER:

https://github.com/LanaSmith1313/mouse_czi_processing

Widefield registration:

https://github.com/LSENS-BMI-EPFL/widefield_lsfm_registration

Local barrel registration:

https://github.com/LanaSmith1313/wS1_barrel_registration

Paper analysis and figures:

https://github.com/LanaSmith1313/lightsheet_paper_analysis

## EXPERIMENTAL MODEL AND STUDY PARTICIPANT DETAILS

All procedures were approved by the Swiss Federal Veterinary Office (License numbers VD-3769, VD-3753, VD-4107 and VD-4201) and were conducted in accordance with the Swiss guidelines for the use of research animals. Mice (male and female) were at least 6 weeks old at the start of the experiments and were kept in a reverse light/dark cycle (light from 7 pm to 7 am), in ventilated cages at a temperature of 22 ± 2 °C with food available ad libitum.

Mice of the following transgenic lines were used (all back-crossed with C57BL/6 mice). For the neocortical laminar analyses, we used six layer-specific Cre lines: Rasgrf2-dCre^48^ (B6;129S-Rasgrf2^tm1(cre/folA)Hze^/J, JAX: 022864), Scnn1a-Cre^49^ (B6;C3-Tg(Scnn1a-cre)3Aibs/J, JAX: 009613), Tlx3-Cre^50^ (B6.FVB(Cg)-Tg(Tlx3-cre)PL56Gsat/Mmucd, MMRRC: 041158-UCD), Sim1-Cre^50^ (B6.FVB(Cg)-Tg(Sim1-cre)KJ18Gsat/Mmucd, MMRRC: 037650-UCD), Rbp4-Cre^50^ (B6.FVB(Cg)-Tg(Rbp4-cre)KL100Gsat/Mmucd, MMRRC: 037128-UCD) and Ntsr1-Cre^51^ (B6.FVB(Cg)-Tg(Ntsr1-cre)GN220Gsat/Mmucd, MMRRC: 030648-UCD). For the inhibitory cell types, we used PV-Cre^52^ (B6;129P2-Pvalb^tm1(cre)Arbr^/J, JAX: 008069), SST-Cre^53^ (Sst^tm2.1(cre)Zjh^/J, JAX: 013044) and VIP-Cre^53^ (Vip^tm1(cre)Zjh^/J, JAX: 010908). For activity-dependent labelling, we used Fos2A-iCreERT2^54^ mice (TRAP2; B6.129(Cg)-Fos^tm2.1(icre/ERT2)Luo^/J, JAX: 030323). All Cre lines were crossed with Cre-dependent nuclear tdTomato reporter mice^55^ (Lox-STOP-Lox, LSL-ntdTomato; B6.Cg-Gt(ROSA)26Sor^tm75.1(CAG-tdTomato*)Hze^/J, JAX: 025106). Widefield imaging was performed in Rbp4-Cre mice, and Neuropixels recordings in WT mice.

## METHOD DETAILS

### MOUSE EXPERIMENTS AND TISSUE COLLECTION

#### Implantation

Mice were anesthetized with isoflurane (1.5% in O_2_), and body temperature was maintained at 37 °C with a heating pad. Eye gel (VITA-POS, Pharma Medica AG) was applied to keep the eyes moist. Carprofen was injected subcutaneously (7.5 mg/kg), and a lidocaine/bupivacaine mixture (lidocaine 6 mg/kg; bupivacaine 2.5 mg/kg) was injected under the scalp at the site of incision. A piece of scalp was removed, the periosteum was removed with a scalpel blade, and the exposed skull was disinfected with povidone-iodine (Betadine, Mundipharma Medical Company). A thin layer of super glue (Loctite 401, Henkel) was applied to the skull, which also made the skull transparent for widefield imaging, and a custom-made metal head-post was secured with dental acrylic (Paladur, Kulzer). Ibuprofen was provided in the drinking water after surgery for 4 days. Head-posts were implanted in the TRAP2, widefield and Neuropixels mice.

#### Neuropixels recordings

After recovery from surgery, mice were trained on an auditory and whisker detection task. Briefly, head-restrained, water-restricted mice were trained to lick a water spout within a 1 s second response window following either a brief auditory or single-whisker stimulus. Successful licking in response to the auditory or the whisker stimulus (Hit trials) was rewarded whereas licking at any other time was not.

On the day of recordings, the Neuropixels probes were coated 3 x 1 min in CM-DiI with 1 min air drying in between each cycle^56^. The probes were inserted at a slow speed (∼5-10 microns/s) through craniotomies and then let to settle for ∼10 minutes. Mice were then perfused at most 1-3 days after the recordings. Neuronal data was then acquired through SpikeGLX, aligned and filtered with CatGT, motion corrected with DREDge, spike-sorted with Kilosort 4, and curated with Bombcell. Both single and multi-unit activity were kept for the figure.

#### Widefield imaging

Rbp4-Cre mice received a retro-orbital injection of 40 µl AAV9-PHP.B-CAG-flex-jGCaMP8m (Plasmid: Addgene 162381; Virus: Bertarelli Foundation Gene Therapy Core Facility, EPFL) to express jGCaMP8m in layer 5 cortical neurons. The vector had a titer of 1.4E13 VG/mL determined by digital PCR (QIAcuity) using an amplicon in the WPRE sequence. The vector was produced by transient transfection using the HEKExpress® cell line and AAV particles were purified by chromatography on POROS AAV9 GoPure affinity resin before concentration and buffer exchange. Four weeks after vector injection, mice were implanted with a head-post and the skull was made transparent, and widefield calcium imaging was performed about 3 weeks after implantation, as described previously^57^. Images of the dorsal cortex (320 × 250 pixels) were acquired at 100 Hz with a 10 ms exposure time under continuous 488 nm illumination. All whiskers on the right side except C2 were trimmed, and the C2 whisker was deflected with a piezoelectric actuator in 75% of trials (3 s trials with a 1 s baseline, separated by 5–6 s). For each pixel, ΔF/F_0_ was computed with F_0_ as the 5th percentile of its values over the session, and stimulated trials (n = 88) were averaged. The whisker-evoked response map (Figure 3D,E) was the mean ΔF/F_0_ over the first 160 ms after stimulus onset minus the mean over the 500 ms before onset, smoothed with a Gaussian filter (σ 3 pixels).

#### Cre driver lines

All Cre driver lines were crossed with the Cre-dependent nuclear tdTomato reporter line, so that Cre-expressing neurons were labelled in their nuclei. Rasgrf2-dCre carries a destabilized Cre that is active only in the presence of trimethoprim (TMP). Rasgrf2-dCre × LSL-ntdTomato mice therefore received an i.p. injection of TMP (250 mg/kg; T7883, Sigma-Aldrich) on three consecutive days. TMP was dissolved fresh each day at 100 mg/ml in DMSO and diluted 1:4 in 0.9% NaCl immediately before injection (10 µl/g body weight). Mice were perfused 10 days after the last injection.

#### c-Fos experiments

TRAP2 mice were implanted with a head-post (Day -10/-9) and handled daily. For the three days prior to labeling (Days -3 to -1) all mice were habituated to head fixation in 20 min sessions within the setups they would be on the labeling day. After the last habituation session (Day -1) mice were randomly distributed into *Control*, *Thirst* and *Whisker* groups. For the *Thirst* group the water bottle was removed to start the 24h of water deprivation and *Whisker* mice were briefly anesthetized with isoflurane in order to trim all right whiskers except the C2 whisker. On the labelling day (Day 0), all the mice were again head-fixed and a small metal particle was placed on the right C2 whisker of the *Whisker* mice. During the 20 min session the C2 whisker was deflected by a 3 ms magnetic pulse at 35 mT, delivered from an electromagnetic coil positioned just underneath the whisker of the mouse, with random inter-trial-intervals of 1.5 to 4 s. This resulted in approximately 300 whisker stimuli in the 20 min session. *Thirst* and *Control* mice were head-fixed for 20 min and did not experience any stimulation. All mice were injected with tamoxifen (4-OHT) immediately upon removal from the behavioral setup and were then returned to their home cage. *Thirst* mice were given access to water 8 h after tamoxifen injection, well outside the TRAPing window. Eight days later (Day 8) all animals were perfused.

4-hydroxytamoxifen (4-OHT; H6278, Sigma) was dissolved in absolute ethanol at 20 mg/ml by shaking for 15 min at 37 °C, aliquoted and stored at −20 °C protected from light. On the day of labelling, an aliquot was redissolved (15 min at 37 °C) and mixed with two volumes of a 1:4 mixture of castor oil and sunflower seed oil. The ethanol was then evaporated by vacuum centrifugation (15 min, 45 °C), giving a final concentration of 10 mg/ml. The solution was kept at 37 °C protected from light and injected i.p. (50 mg/kg) immediately after the session^54^.

#### Perfusion

At the end of the experiments, all mice were deeply anesthetized with sodium pentobarbital (150 mg/ml, i.p.) and transcardially perfused with 15 ml phosphate-buffered saline (PBS) with heparin (20 units/ml) followed by 15 ml of 4% paraformaldehyde (PFA, Electron Microscopy Sciences) in PBS. Brains were extracted, post-fixed overnight in 4% PFA at 4 °C on a shaker, rinsed 2–3 times and stored in PBS at 4 °C until clearing.

### TISSUE PROCESSING AND IMAGING

#### iDISCO+ with direct immunolabelling

We largely followed the published iDISCO+ procedure^13^, with a change to the immunostaining steps where we work with a directly conjugated primary antibody instead of a secondary antibody. All steps were performed protected from light, in 25 ml glass vials on a shaker at room temperature (RT) unless stated otherwise. Brains were dehydrated in a methanol/H_2_O series (20%, 40%, 60%, 80%, 100%, 100%; 1 h each) and delipidated overnight in 66% dichloromethane (DCM)/33% methanol. Then washed in 100% methanol (2 × 1 h), chilled at 4 °C and bleached overnight at 4 °C in fresh 5% H_2_O_2_ in methanol. Samples were then rehydrated (80%, 60%, 40%, 20% methanol, PBS; 1 h each) and washed in PTx.2 (PBS with 0.2% Triton X-100; 2 × 1 h). They were incubated in 5 ml tubes on a rotator at 37 °C, first in permeabilization solution (PTx.2 with 20% DMSO and 2.3% glycine) for 3 days and then in blocking solution (PTx.2 with 10% DMSO and 3% BSA) for 2 days. Samples were then incubated for 7 days at 37 °C in goat anti-tdTomato antibody (AB8181, Sicgen, RRID: AB_2722750; 1:600) directly conjugated to Alexa Fluor 647 (Alexa Fluor 647 Conjugation Kit, ab269823, Abcam), diluted in PTwH (PBS with 0.2% Tween-20 and 10 µg/ml heparin) with 5% DMSO and 3% BSA. Samples were washed in PTwH (5 × 1 h, then 3 × 2 h) and dehydrated again in a methanol/H_2_O series (20% to 100%, 1 h each; overnight in 100% methanol). They were delipidated in 66% DCM/33% methanol for 3 h and in 100% DCM (2 × 15 min), and immersed in ethyl cinnamate for refractive-index matching, in which they were stored until imaging.

#### iDISCO+ without immunolabelling

Brains from the widefield imaging and Neuropixels recording mice were cleared without immunolabelling in 3 days, using published protocols^56^, but with ethyl cinnamate for refractive-index matching. All steps were performed at room temperature. Brains were dehydrated in a methanol/H_2_O series (20%, 40% and 60%, 1 h each; 80% overnight; 100%, 2 × 1 h), delipidated overnight with shaking in 66% DCM/33% methanol and washed in 100% DCM (2 × 20 min). They were then immersed overnight in ethyl cinnamate without shaking and stored protected from light until imaging.

#### Light-sheet imaging

All brains were imaged with the same light-sheet microscope (Zeiss Lightsheet Z1, EPFL BioImaging and Optics Platform; ZEN Black), equipped with two PCO Edge 5.5 sCMOS cameras (16-bit, 6.5 µm pixels), a Fluor 2.5×/0.12 detection objective and two LSFM 5×/0.1 illumination objectives. Brains were mounted in ethyl cinnamate, with the olfactory bulbs pointing down and the dorsal cortex facing the detection objective, so that the imaging planes corresponded to horizontal sections. The light sheet was aligned for a refractive index of 1.557. Each plane was illuminated from both sides with pivot scanning to reduce shadows, and the two sides were fused online. Autofluorescence was excited at 488 nm in all brains. Each brain was acquired as a grid of tiles with 10% overlap and saved as one CZI file. The acquisition settings differed between the two groups of brains as follows:

The brains containing labeled nuclei were imaged at 1.15× zoom. Autofluorescence was excited at 488 nm and the signal (Alexa Fluor 647) at 638 nm, both at 5% laser power, with an exposure time of 100 ms. The two channels were acquired simultaneously on the two cameras, with emission split by the GFP/560/F_RED beam splitter and detected through a bandpass filter of 505–545 nm and a longpass filter of 660 nm. Each brain was imaged as a 4 x 5-6 grid of tiles of 1,920 × 1,800 pixels and 1,200–1,600 planes, at a voxel size of 1.585 × 1.585 µm in x/y and 5.3–5.7 µm in z. Imaging took about 2 h and produced 350–450 GB per brain.

The Neuropixels and widefield brains were imaged at 0.5× zoom. Autofluorescence was excited at 488 nm and CM-DiI at 561 nm, at about 30% and 50% laser power, with an exposure time of 100 ms; the widefield brains were imaged in the 488 nm channel only. The two channels were acquired simultaneously on the two cameras, with emission split by the GFP/560/RFP beam splitter and detected through bandpass filters of 505–545 nm and 575–615 nm. Each brain was imaged as a 3 × 8–9 grid of tiles of 1,000 × 500 pixels and 1,000–1,200 planes, at a voxel size of 3.645 × 3.645 µm in x/y and 5.3–5.7 µm in z. Imaging took about 2 h and produced 45–60 GB per brain.

### ASTER

ASTER is a Nextflow workflow^32^ that takes a light-sheet dataset of a whole brain to cell positions in atlas space. It has four modules: 1) stitching and fusion; 2) registration; 3) registration evaluation and selection; and 4) spot detection (Figure 1). ASTER runs on a workstation or on a high-performance computing cluster (SLURM). On a cluster, each brain is processed as an independent set of jobs, so brains run in parallel. On first use, ASTER installs the software it needs (Fiji with BigStitcher, the Brainreg, OME-Zarr, Spotiflow and Cellfinder environments, and the reference atlas) and caches it for later runs. Python steps run in an Apptainer. Data are copied automatically between the storage server and the cluster, and an interrupted run can be resumed from the last completed step (Nextflow -resume). A failing task is retried once. If it fails again, only that brain’s downstream steps are dropped, and the failure is reported at the end of the run. Each module is a separate Nextflow process that can be skipped with a ‘--skip_*’ option, and all parameters are set in one configuration file (nextflow.config). For each brain, ASTER records which registration and which detection run produced the atlas-space cells (detection_info.json). The modules run for each experiment are listed in Figure S2.

#### Stitching

ASTER starts from one raw file per brain. Zeiss CZI files were read with a fast custom CZI loader (https://github.com/BIOP/quick-start-czi-reader). Any other file that Bio-Formats can open with tile positions in its metadata (e.g. .lif, .nd2, .ims, .ome.tiff) is read with BigStitcher’s Bio-Formats-based automatic loader, without resaving. After this step, all formats are processed the same way, as a BigStitcher dataset^28^. The data in this study were CZI files.

Channels were aligned first: pairwise shifts between the two channels of each tile were computed by phase correlation on downsampled images (4 × 4 × 2 in x, y, z). Shifts with a cross-correlation below 0.7 or larger than 50 pixels were discarded, and the remaining shifts were applied after global optimization (two-round strategy, using the stage metadata to place unconnected tiles). Tiles were then aligned in the same way using the autofluorescence channel, and the alignment was refined by iterative closest point matching of interest points (downsampling 8 × 8 × 4, average-threshold interest points, maximum error 5 pixels). Tiles were fused at full resolution with smooth-average blending, and each channel was saved as one 3D TIFF file. The signal channel was also converted to a multiscale OME-Zarr^58^ for spot detection. All stitching and fusion parameters (downsampling, correlation and shift thresholds, interest-point settings, fusion method and output resolution) can be changed in the configuration file.

#### Registration

The fused autofluorescence channel was registered to a reference atlas with Brainreg^29,30^ (v1.0.13). Brainreg downsamples the image to the atlas resolution and uses NiftyReg^59^ for reorientation, affine registration and freeform (B-spline) registration. Unless stated otherwise, we used the Perens LSFM atlas at 20 µm (perens_lsfm_mouse_20um^12^) as a reference. Its brain was built from iDISCO+-cleared brains imaged by light-sheet microscopy, so its contrast resembles our autofluorescence channel, and its regions follow the Allen CCFv3^11^. Any atlas of the BrainGlobe Atlas API^16^ can be selected with one parameter and is downloaded on first use. All Brainreg parameters are set in the configuration file. Three of them (bending energy weight, grid spacing and floating-image smoothing) can be given as lists, in which case ASTER runs one registration for every combination of values, in parallel; a single value gives a single registration. We used affine 6 steps (5 used), freeform 6 steps (4 used), reference and floating smoothing σ −1 and 128 histogram bins, and swept the bending energy weight (0.7, 0.8, 0.9) and the grid spacing (−30, −40, −50), giving nine registrations per brain. One of them was then selected automatically (see Registration evaluation), and its deformation fields were used to map the signal channel and the detected cells into atlas space.

#### Registration evaluation

Each registration of the sweep was scored in sample space at atlas resolution, by how well the warped atlas fitted the outline of the brain and by how much it distorted the atlas structures.

To segment the brain tissue, the downsampled autofluorescence channel was smoothed (Gaussian, σ=3 voxels) and thresholded at the background mode plus 3 robust SDs. Voxels with intensity below threshold and connected to the image border were set to background. The rest was processed by a closing operation (5-voxel cube) and reduced to its largest connected component, so that ventricles and dim tissue inside the brain were included. To make the comparison insensitive to segmentation errors, debris more than 1 mm from the brain was removed and the mask was resized to the volume of the warped atlas, so that only the shape of the fit was scored.

The fit to the brain outline was quantified by the Sørensen-Dice coefficient between the volume-matched mask and the warped annotation, computed over the anteroposterior range from 22.2% to 95% of the consensus annotation’s extent, which excludes the olfactory bulbs and the posterior cut face. The olfactory bulbs were excluded because their size and shape varied between brains with extraction and mounting. Distortion was quantified as the spread of the change in structure volumes. For each atlas structure larger than 0.1 mm³, we computed the log ratio of its registered volume to its atlas volume, subtracted the median log ratio (the global scale) and took the standard deviation of the residuals.

ASTER then selected one registration per brain. Registrations with a distortion above 0.066 (that is, structure volumes that differed from their atlas volumes by more than about 6.6% (SD), after removing the global scale) were discarded, those within 0.005 of the best Dice were considered equivalent, and among them the one with the lowest distortion was selected. For each brain, ASTER writes a figure comparing all registrations of the sweep (Figure 2) and an evaluation of whether the scores of the selected registration indicate a good fit. Visual inspection of the selected registration is nevertheless recommended.

#### Spot detection

Cells were detected in the full-resolution signal channel with Spotiflow^31^, a deep-learning spot detector that predicts a multiscale Gaussian heatmap and a stereographic flow field for subpixel localization. We trained a 3D Spotiflow model from scratch on 129 manually annotated crops from 11 TRAP2 x LSL-ntdTomato mice (114 crops of 256 × 256 × 64 voxels and 15 of 128 × 128 × 128 voxels; 16,194 cells, one point per cell), split into 106 training, 12 validation and 11 held-out crops. For training, each annotated cell was represented in the target heatmap by a Gaussian with σ = 3 voxels, the heatmap was predicted at the full resolution of the image (grid 1), and the network was trained on random crops of 64^3^ voxels. After training, the probability threshold was set to the value that maximized the F1 score on the validation crops. In ASTER, Spotiflow (v0.6.2) runs on the OME-Zarr in tiles of at most 256 × 256 × 256 voxels on one GPU (NVIDIA H100). The model can be trained further with additional annotations, for example for other markers or imaging conditions, and a different model can be selected by changing one parameter.

Because ASTER is modular, the spot detection step can be replaced by another detector. As an example, we used Cellfinder^17^, which can be run instead of, or in addition to, Spotiflow. In our comparison, Spotiflow was the most accurate of the detectors tested (see Spot detection evaluation), and all cell analyses in this study used Spotiflow detections. This modularity allows for ASTER to be adapted to existing workflow.

Finally, detections were mapped into atlas space with the deformation fields of the selected registration, and cells outside the atlas or in the olfactory bulbs were removed.

#### Spot detection evaluation

We compared Spotiflow with three other cell detection methods. The first was Cellpose^38,60^, a segmentation method, from whose masks one point per cell was taken at the centroid; we used the pretrained Cellpose-SAM model (Cellpose) and a model fine-tuned on our data (Cellpose FT). The second was the cell detection of the AIND SmartSPIM pipeline^39^, which proposes candidates with a Laplacian-of-Gaussian filter and classifies them with a convolutional network; we used it with the provided classifier (AIND thr.) and with a fine-tuned classifier (AIND, FT). The third was Cellfinder^17^ (brainglobe 1.3.2), which proposes candidates with a ball filter and classifies them with a convolutional network; we used it with the provided classifier (Cellfinder thr.) and with a fine-tuned classifier (Cellfinder FT, Figure S4A). The candidate detection algorithm of Cellfinder was tuned on labelled data so that it found nearly all annotated cells, and the classification thresholds of AIND and Cellfinder were set to the values that gave the best F1 score on the labelled validation crops. All fine-tuned models were trained on the same training crops as Spotiflow.

The evaluation set consisted of 10 crops of 256 × 256 × 64 voxels from 7 mice that were not used for training (8 crops from 6 TRAP2 mice and 2 from one Scnn1a-Cre mouse; 1,268 cells, 27–326 per crop). These crops were annotated from scratch with one point per cell.

Predictions were matched to annotations one-to-one with the Hungarian algorithm, and a prediction within 3 voxels of an annotation counted as a true positive (implementation from Spotiflow 0.6.2). Because the voxels are anisotropic, this corresponds to about 4.8 µm in x/y and 16–17 µm in z. F1 score, precision and recall were computed for each crop. Run time was measured from the crop in memory to the cell coordinates on one NVIDIA H100 GPU and 16 CPU cores, after a warm-up pass.

For the whole-brain density maps (Figure 5), detections in Perens atlas space were binned and smoothed (Gaussian, σ 30 µm) and displayed as maximum projections of 400 µm slabs.

#### Widefield imaging registration

To assign atlas areas to widefield pixels, we registered the light-sheet volume of each mouse to the widefield image of the same brain by matching the surface blood vessels. The matching started from the ASTER output of whole brain registration of the autofluorescence channel, using the downsampled and coronally reoriented image and the registered atlas and deformation fields to assign atlas labels and atlas coordinates. The other inputs were the widefield reference image to be registered, in the same pixel frame as the functional data, and priors on the imaging angle, that is, the expected lateral and anteroposterior tilt of the brain under the widefield camera.

To compare the light-sheet volume with the widefield image, we computed a two-dimensional projection of its cortical surface. The brain was segmented by thresholding the smoothed volume halfway between the median intensities inside and outside the registered atlas, and intensities were divided by the local tissue level (Gaussian, σ 150 µm). Viewing directions were defined as lateral and anteroposterior tilts relative to the brain’s own axes. For a given view, the first tissue surface was found along each ray. The projected image was the mean intensity 13–76 µm below the surface, where the surface vessels are visible.

The part of the widefield image used for the fit, the window of cortex visible through the transparent skull, can be drawn by hand or detected from the trial-averaged ΔF/F_0_ movies; here it was detected automatically. Pixels whose time course correlated with that of the cortex (r > 0.3), which bone and dental cement lack, were split along the sagittal sinus and the window edge by a watershed, and the most strongly correlated region was kept and smoothed. For fitting, this mask was eroded by 80 µm.

Both images were then reduced to vessel maps with a Frangi filter. The light-sheet projection was restricted to the isocortex surface without steep edges and fissures, log-transformed and flat-field corrected, with debris, bubbles and holes set to the mean tissue level, filtered (σ 25–100 µm) and segmented by hysteresis thresholding (0.06 and 0.2). The widefield image was log-transformed, flat-field corrected inside the fitting mask and filtered (σ 52–104 µm), and only the large pial vessels were kept (the top 12% of the filter response, in segments longer than 650 µm).

The light-sheet projection was mapped onto the widefield image by a 2D affine transform that maximized the normalized cross-correlation (NCC) of the two vessel maps inside the fitting mask. The fit was penalized when the light-sheet cortex covered less than 85% of the window, when scale anisotropy or shear exceeded 0.15, and when the view deviated from the imaging-angle prior (30° lateral, 0° anteroposterior tilt; quadratic penalty, 0.01 NCC for a 5° deviation). The scale was bounded to a widefield pixel of 21.1–31.7 µm in the cleared brain (26 µm in vivo, allowing for shrinkage or expansion with clearing), as larger scales let large vessels of the other hemisphere line up.

To find a starting transform, views within ± 15° of the prior (5° steps) were searched with all in-plane rotations and scales, the translation was found by template matching, and the best placements were refined with Powell’s method. This start was then refitted on a finer grid of views around the prior (lateral ± 6°, anteroposterior ± 20°, 2° steps), and the view with the best objective averaged over its 3 × 3 neighborhood was chosen.

Each pixel of the projection was given the shallowest atlas label 50–300 µm below the surface, and the labels were warped into the widefield image (nearest neighbor; for display, grouped into cortical areas and smoothed with a 180 µm mode filter). To express widefield pixels in atlas coordinates, every pixel inside the outline of the imaged hemisphere’s cortex, also beyond the window, was mapped to the light-sheet point 50 µm below the surface and then through the *Brainreg* deformation fields into the atlas. In atlas space (Figure 3E, G), the atlas was shown tilted by the imaging-angle prior (30° lateral), so that it resembles the widefield image.

Because the surface labels do not give the areas of deeper cells, area borders were also taken at layer 5 (Figure 3F). In the volume rotated to the fitted view, each surface pixel was followed along the camera’s line of sight (10 µm steps, up to 1.5 mm) to the first isocortex voxel in layer 5 or deeper within the imaged hemisphere, and took its area; pixels that never reached layer 5 took the nearest label. As this line is not the cortical column, it can reach layer 5 in a neighboring area where the cortex slopes away from the camera. The layer 5 maps in atlas space used the same points, and the atlas borders were taken in the same way along the lines of the rotated atlas view.

For validation, the whisker-evoked response (see *Widefield imaging*), which was not used in the fit, was compared with the mapped wS1 border inside the window, as the image edges carry artefacts. We report whether the response peak lay in wS1 and its distance from the border, and the fractions of the top 1% of response pixels and of the area above half the peak response that lay in wS1.

### Barrel field analyses

#### Bottom of barrel detection

We took the bottom of the barrels as the L4/L5 border and detected it in the autofluorescence channel, in which the L4 barrels are brighter than the layers below. Along a line from the pia to the white matter, autofluorescence therefore rises to a peak in L4 and drops below it, and we placed the barrel bottom halfway down this drop.

Depth was normalized to cortical thickness, from 0 at the pia to 1 at the white matter. A single column through a septum has no barrel peak, so the cortex was divided into 100 µm patches along the surface, and each patch was given the voxels of all patches within 200 µm, about one barrel and its septum. For each patch, the autofluorescence (smoothed with a Gaussian, σ 14 µm) was averaged in bins of 0.02 normalized depth, and the slow change in brightness from pia to white matter was removed (difference of Gaussians, σ 1 and 6 bins). The L4 peak was the maximum between normalized depths of 0.25 and 0.6, the trough was the minimum within 0.3 below the peak, and the barrel bottom was the depth at which the profile fell halfway from peak to trough (interpolated between bins). Each patch then took the median of the estimates within 200 µm, which also filled patches without a peak.

#### Barrel registration

Barrels were registered separately for each hemisphere by fitting the barrel annotation of Bolaños-Puchet et al. (2024)^35^ to the barrels visible in the autofluorescence channel. Its input is the output folder of the whole-brain registration, in sample space at the atlas resolution. The whole-brain registration was used only to locate the hemisphere and the barrel field and to provide the pial and white-matter surfaces, while the barrels themselves were found in the autofluorescence image. A flatmap of the CCF (10 µm) and the barrel atlas were used to build the barrel template (below). To assign detected cells to barrels, their positions in the same downsampled space can be added.

To follow the brain’s own L4, the flat view was sampled at a fixed distance above the barrel bottom (see *Bottom of barrel detection*). For this detection, the columns followed the streamlines of the flattened barrel field, depth was measured below the tissue surface after closing it with a 400 µm ball, so that depth under notches and tears was measured from where the surface would be, and the detected bottom was smoothed over the flat view (Gaussian, σ 50 µm). Two distances were tried, one giving the best band-pass contrast and one giving the best match to the barrel pattern; the whole fit was run at both, and the one that matched more barrels was kept. Lesions, vessels and debris were masked, the image was band-pass filtered, and barrels were segmented by watershed from local intensity maxima.

The detected barrels were then matched to the template. A synthetic barrel pattern was first searched over scale (0.7–1.4), rotation (±20°) and shift (±600 µm), and the five best placements were kept as starting points. From each of these, barrels were paired by coherent point drift, first affine and then non-rigid^61^, and the pairs were refined by one-to-one Hungarian assignment, re-pairing and leave-one-out removal of outliers. Of the placements whose correlation was within 0.02 of the best, the one best explained by an affine map was kept, which guards against naming errors in which the barrel rows are shifted by one. Finally, the template was warped onto the detected barrels with a thin-plate spline through the matched barrel centers, with the smoothing set by leave-one-out cross-validation. Away from the barrels, the warp is close to affine.

To return to three dimensions, each voxel was assigned to the template barrel whose outline in the flat view contained it, following the column definition of Bolaños-Puchet et al. (2024). Within each column, depth was mapped piecewise linearly so that the pia, barrel bottom and white matter of the brain matched those of the atlas. The inverse flatmap then converted each flat position and depth into a CCF voxel, and the result was saved as *Brainreg*-style deformation fields that existing *BrainGlobe* tools can read. The other hemisphere was mirrored and registered in the same way.

#### Assessing registration in wS1

To measure how well the whole-brain registration aligned the cortical layers, we compared the L4/L5 border of the registered atlas with the barrel bottom detected in the image (see *Bottom of barrel detection*), in 100 hemispheres from 50 mice: the layer-specific Cre, inhibitory Cre and TRAP2 brains (MS274 excluded; its barrel registration failed). For each brain, the registration selected by ASTER was used. In each column of the registered wS1, the atlas L4/L5 border was placed midway between the deepest L4 voxel and the shallowest L5 voxel, and the shift was the depth of this border minus the depth of the detected barrel bottom, so that positive values mean the atlas border lies too deep. Each hemisphere was summarized by the median over its columns. In the same columns, the pia shift was the distance between the top of the registered isocortex and the surface of the tissue in the autofluorescence channel, positive when the registered surface lay inside the tissue, and each hemisphere was summarized by the mean over its columns (the column values fall on 20 µm voxel steps).

The barrel map shift was the Euclidean distance, in the flat L4 view, between the center of the barrel map before and after barrel registration. The map center was the mean position of the 33 barrel centers, each taken as the centroid of the barrel’s area in the flat view, with every barrel weighted equally.

#### Inhibitory cell types whole brain comparison

For each PV-, SST- and VIP-Cre brain, we used the selected registration and the Spotiflow detections. Densities were compared with Kim et al. (2017)^41^, who imaged the same Cre lines crossed with a nuclear H2B-GFP reporter by serial two-photon tomography. For each of Kim’s leaf regions with a non-zero density in both datasets, we computed the Spearman correlation of densities across regions, overall and per major brain division, and the median log10 ratio of our density to Kim’s. In wS1, cells were assigned to barrel columns with the barrel registration, and the number of cells in the C2 column (pia to white matter) was compared with Kiritani et al. (2023)^43^. For the depth distribution in C2, cells were assigned to C2 with the barrel registration, and their depth was measured in each brain’s own image: normalized depth was the distance to the pia divided by the local cortical thickness, with the pia and the bottom of the cortex found in the autofluorescence channel. Depths were binned in 10 bins from 0 to 1, as in Kiritani et al. (2023).

Hemispheres with a local loss of labelling were excluded from C2 analyses. A hemisphere was kept only if the mean count in the eight surrounding barrel columns (B1–B3, C1, C3, D1–D3; each scaled to the atlas volume of C2) was at least 0.75 times the median for that line. This excluded two PV and two VIP hemispheres.

#### Brain-wide screen of significant differences

c-Fos-labelled cell counts were tested in each region of the atlas with a cohort-mean count of at least 10 cells (689 regions). This filter does not use group labels. Cells assigned to fiber tracts or ventricles were not considered, because c-Fos is a neuronal marker. For each region, counts were modelled with a negative-binomial generalized linear model with group as a factor and log(total cells of the mouse) as an offset, so that the group coefficients are log shares of the mouse’s cells. Because per-region maximum-likelihood dispersions are unstable with 19 mice, each dispersion was shrunk towards a cohort-wide trend (α = a0 + a1/mean count), with a log-normal prior whose width was the spread of the maximum-likelihood estimates around the trend minus their expected sampling spread (maximum a posteriori estimate on a log-spaced grid). For each region and pair of groups, the test statistic was the signed square root of the likelihood ratio. The family-wise error rate over regions was controlled by a max-statistic permutation test. For every relabeling of mice between the two groups (1,716 relabeling for comparisons with the Thirst group), the whole model, dispersions included, was refitted and the maximum statistic over regions was recorded. The threshold was the 95th percentile of this null distribution.

#### Decoding analysis

Mice were classified from the log share of cells in each of the 689 regions, log((count + 0.5) / total cells of the mouse), with L2-regularised logistic regression (C = 1, fixed before the analysis; scikit-learn). Features were z-scored within each training fold, and performance was measured by leave-one-mouse-out cross-validation as the balanced accuracy of the held-out predictions. Significance was assessed by an exact permutation test, in which the whole cross-validation was rerun for every relabeling of the mice (1,716 relabeling for comparisons with the Thirst group, 924 for Whisker versus Control). Decoding was repeated after removing MEPO, SFO, OV and the periventricular region that contains them.

## QUANTIFICATION AND STATISTICAL ANALYSIS

All tests were two-sided with α = 0.05. Values are given as mean ± SD unless stated otherwise, and n is given in the figure legends. Analyses were done in Python with SciPy, statsmodels and scikit-learn.

For spot detection evaluation, per-crop F1 scores of Spotiflow were compared with each other method with paired Wilcoxon signed-rank tests (n = 10 crops). The relation between run time and number of cells per crop was measured with Spearman’s correlation.

In c-Fos experiments, total cell counts were compared across groups with a one-way ANOVA. Region-wise tests and decoding are described above (family-wise error and significance by permutation). The barrel-column analyses (Figures 7I, 7J and S6C–E) excluded one Thirst mouse whose barrel registration failed in the contralateral hemisphere; this mouse was also left out of the registration comparison in wS1 (Figures 4C, 4I and S3). In the remaining mice, the percentage of the brain’s labelled cells in each column (C2, surround) was analyzed with a two-way mixed ANOVA (group between mice, hemisphere within mice), and the interaction was confirmed with a permutation test (20,000 permutations). Follow-up comparisons were paired t-tests between hemispheres within each group and Welch t-tests between Whisker and each of the other two groups in each hemisphere, Holm-corrected over the seven tests per column. Normality of residuals (Shapiro-Wilk) and equality of variances (Levene) were checked, and the results were unchanged with log(contra/ipsi) and with a Kruskal-Wallis test on contra − ipsi. Cell density in C2 and the surround was compared by a one-way ANOVA of the C2 − surround difference across groups (equivalent to the group × column interaction of a mixed ANOVA), followed by paired t-tests within each group, Holm-corrected over the three groups. The asymmetry index of the atlas barrel field was tested against zero with a one-sample t-test in each group.

## Supplemental information

**Figure S1.**
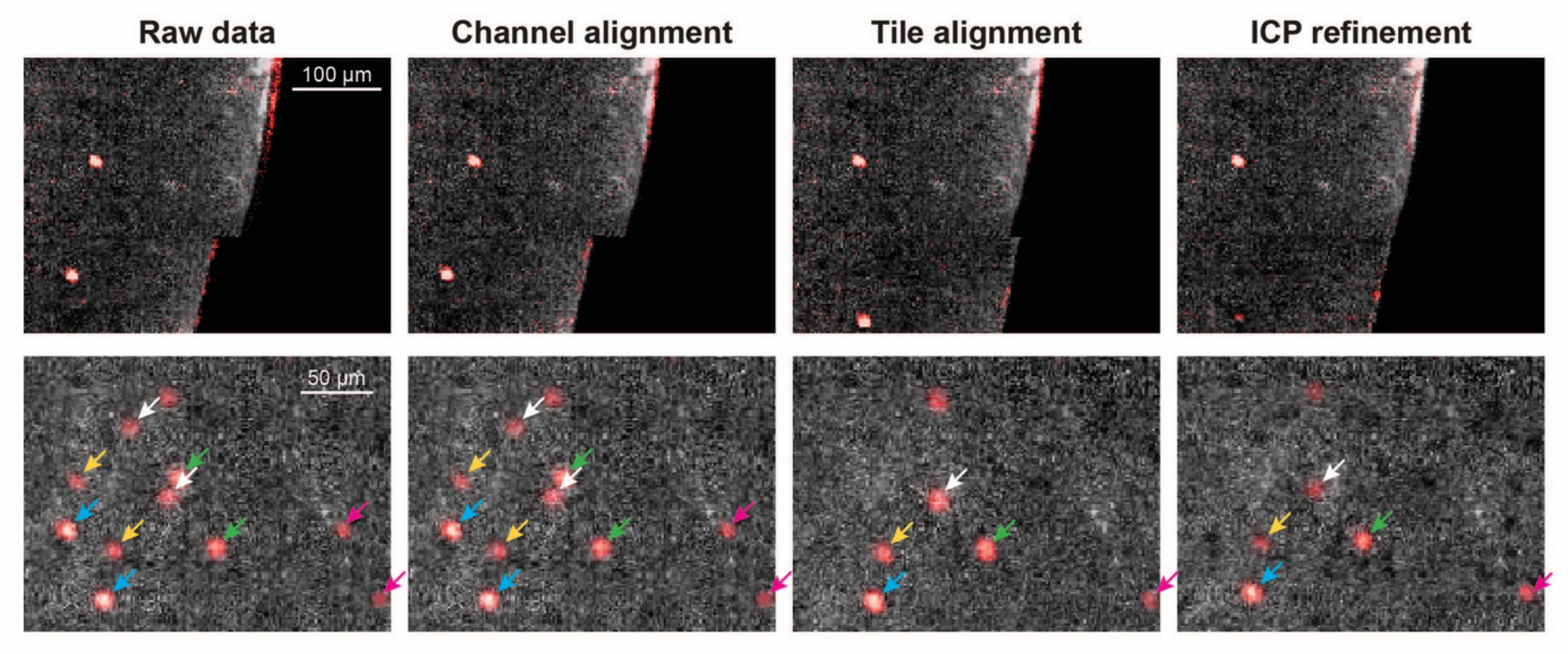
Stitching and fusion steps in ASTER, related to Figure 1. The same field of view of one TRAP2 brain (24 tiles) is shown after each step of stitching and fusion with BigStitcher. Autofluorescence, grey; TRAP2-labelled cells red. Each tile is placed by its stage position (raw data), then the signal channel is aligned to the autofluorescence channel within each tile (channel alignment), the tiles are aligned to each other (tile alignment), and the alignment is refined with an affine transform per tile and channel by iterative closest point (ICP) refinement, which also corrects small differences in scale between the channels.

**Figure S2.**
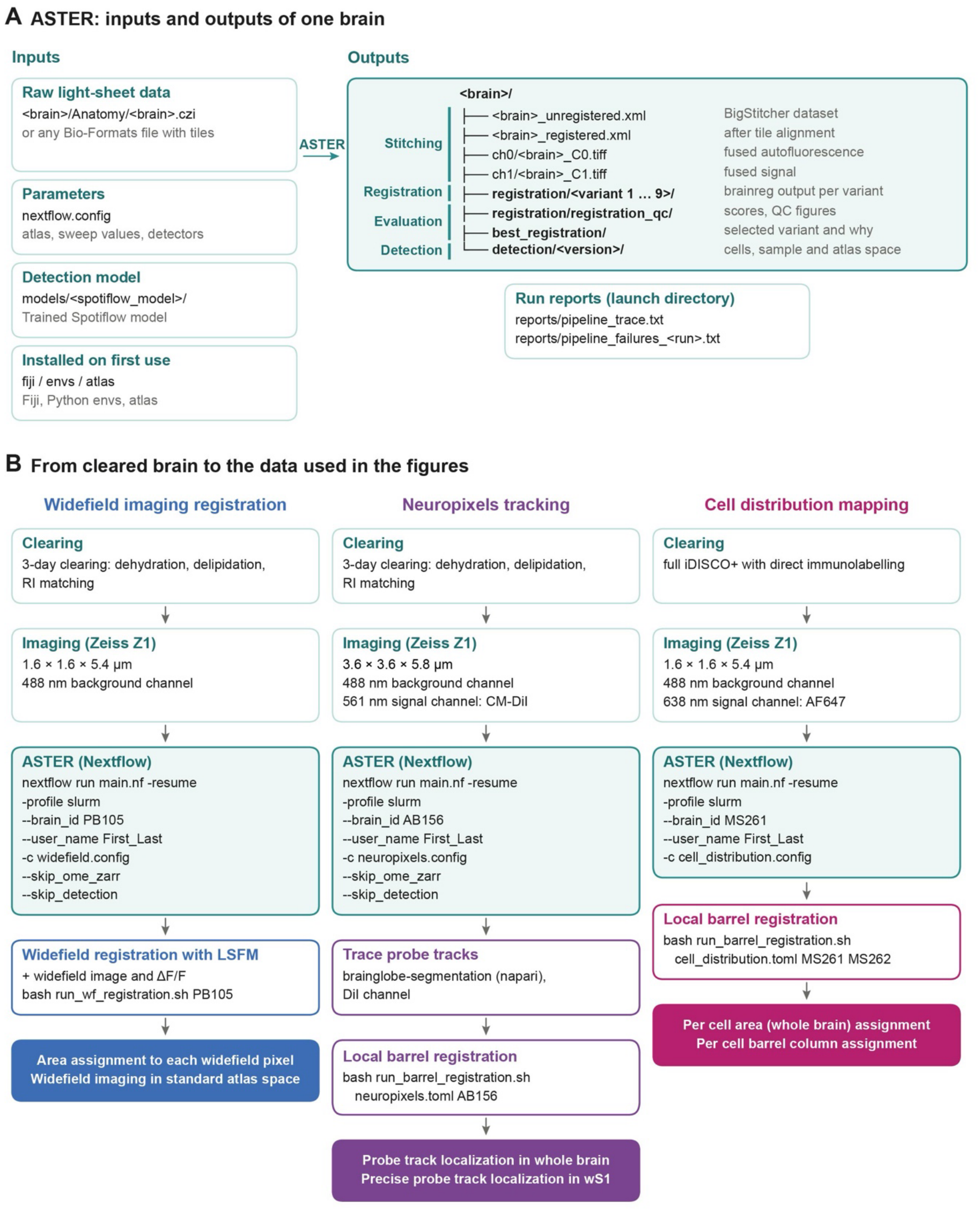
Inputs, outputs and processing steps of ASTER for each type of experiment, related to Figure 1. **A** Inputs and outputs of ASTER for one brain. Inputs are the raw light-sheet data (one CZI file per brain, or any Bio-Formats file with tile positions), the parameters in nextflow.config (atlas, registration sweep, detection method), the trained Spotiflow model, and the software, Python environments and atlas that ASTER installs on first use. For each brain, ASTER writes the stitched BigStitcher dataset before and after tile alignment, one fused TIFF stack per channel, the Brainreg output of each registration in the sweep, the registration scores and quality-control figures, the selected registration, and the detected cells in sample and atlas space. Run reports (Nextflow trace and failures) are written to the launch directory. **B** Processing steps from the cleared brain to the data used in the figures, for the three types of experiment in this study: widefield imaging registration (Figure 3), Neuropixels probe tracking (Figure 4) and cell distribution mapping (Figures 5–7). For each, the clearing protocol, the imaging settings (voxel size and channels), the ASTER command and options, and the subsequent steps are given. Brain IDs are examples.

**Figure S3.**
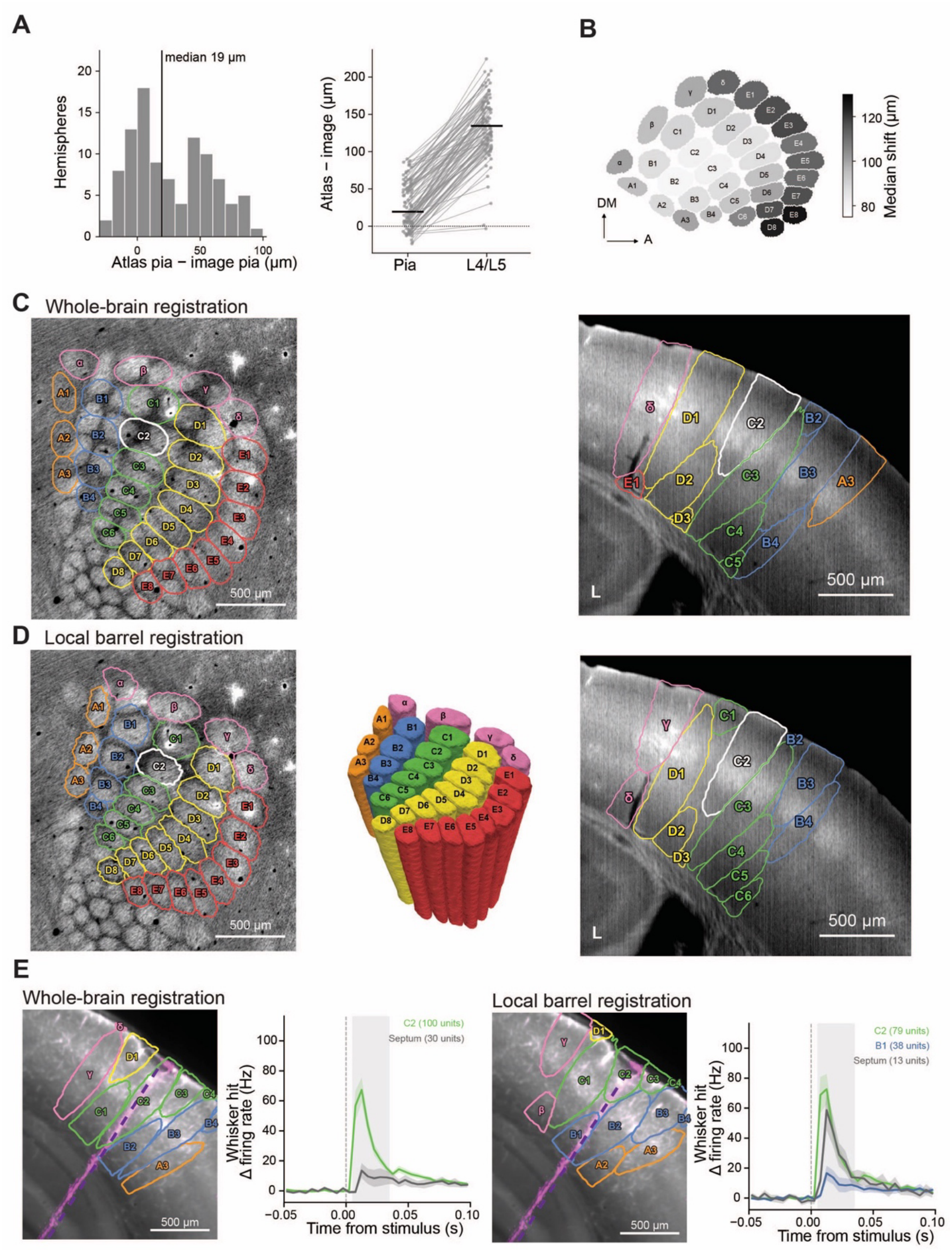
Laminar shift of the whole-brain registration in the barrel field and local barrel registration, related to Figure 4. **A** *Left*, Distance between the top of the registered isocortex and the pia found in the autofluorescence image, per hemisphere. Vertical line, median (19 µm). *Right*, The same distance (Pia) and the distance between the atlas L4/L5 border and the barrel bottom (L4/L5; as in Figure 4C) for each hemisphere. n = 100 hemispheres from 50 mice. **B** Lateral shift of each barrel centre between the whole-brain and the local registration, median over the 100 hemispheres of Figure 4I, shown on the barrel template. The median shift ranges from 79 µm (B2) to 126 µm (E8). A, anterior; DM, dorsomedial. **C** Barrels of the whole-brain registration in the example hemisphere of Figure 4A–I. *Left*, On the flat projection of L4 (as in Figure 4F). *Right*, The barrel columns cut by a coronal section (40 µm thick) **D** As (C), after the local barrel registration. *Middle*, the barrel columns of the local registration in 3D. **E** Barrel columns along a Neuropixels probe track (dashed) in the example mouse of Figure 4J–M, from the whole-brain registration (left) and the local registration (right), and the change in firing rate after the whisker stimulus on hit trials for the units assigned to each column. Mean ± SEM over units; 5 ms bins; baseline (50 ms before the stimulus) subtracted. Dashed line, stimulus onset.

**Figure S4.**
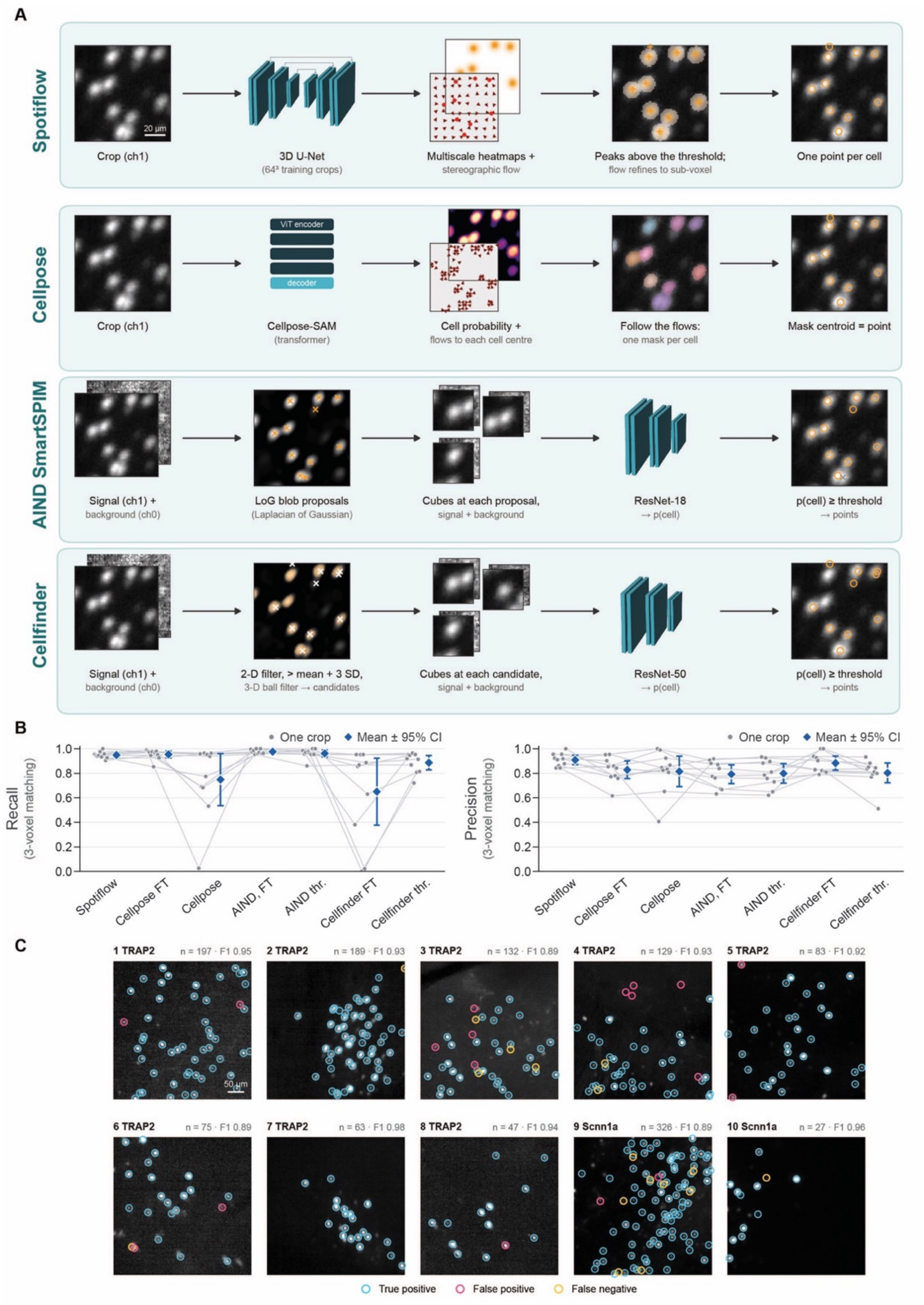
Cell detection methods compared, with recall, precision and all evaluation crops. **A** Schematic of each detection method. *Spotiflow*: a 3D U-Net, trained from scratch on our annotations, predicts multiscale heatmaps and a stereographic flow towards the nearest spot center. Peaks above threshold are refined to sub-voxel positions with the flow, giving one point per cell. *Cellpose*: Cellpose-SAM predicts a cell probability and flows towards each cell center, which are followed to obtain one mask per cell, and the mask centroid is taken as the cell position. *AIND SmartSPIM*: candidates are proposed with a Laplacian-of-Gaussian filter, and cubes of signal and background around each candidate are classified by a ResNet-18. *Cellfinder*: candidates are found with a 2D filter (above mean + 3 SD) and a 3D ball filter, and cubes of signal and background around each candidate are classified by a ResNet-50. Points with p(cell) above threshold are kept. **B** Recall (left) and precision (right) of each method on the 10 evaluation crops, with the same matching as in Figure 5B (one-to-one Hungarian matching, true positive within 3 voxels). **C** All 10 evaluation crops (8 c-Fos crops from 6 TRAP2 mice and 2 crops from a Scnn1a-Cre mouse) with the *Spotiflow* detections.

**Figure S5.**
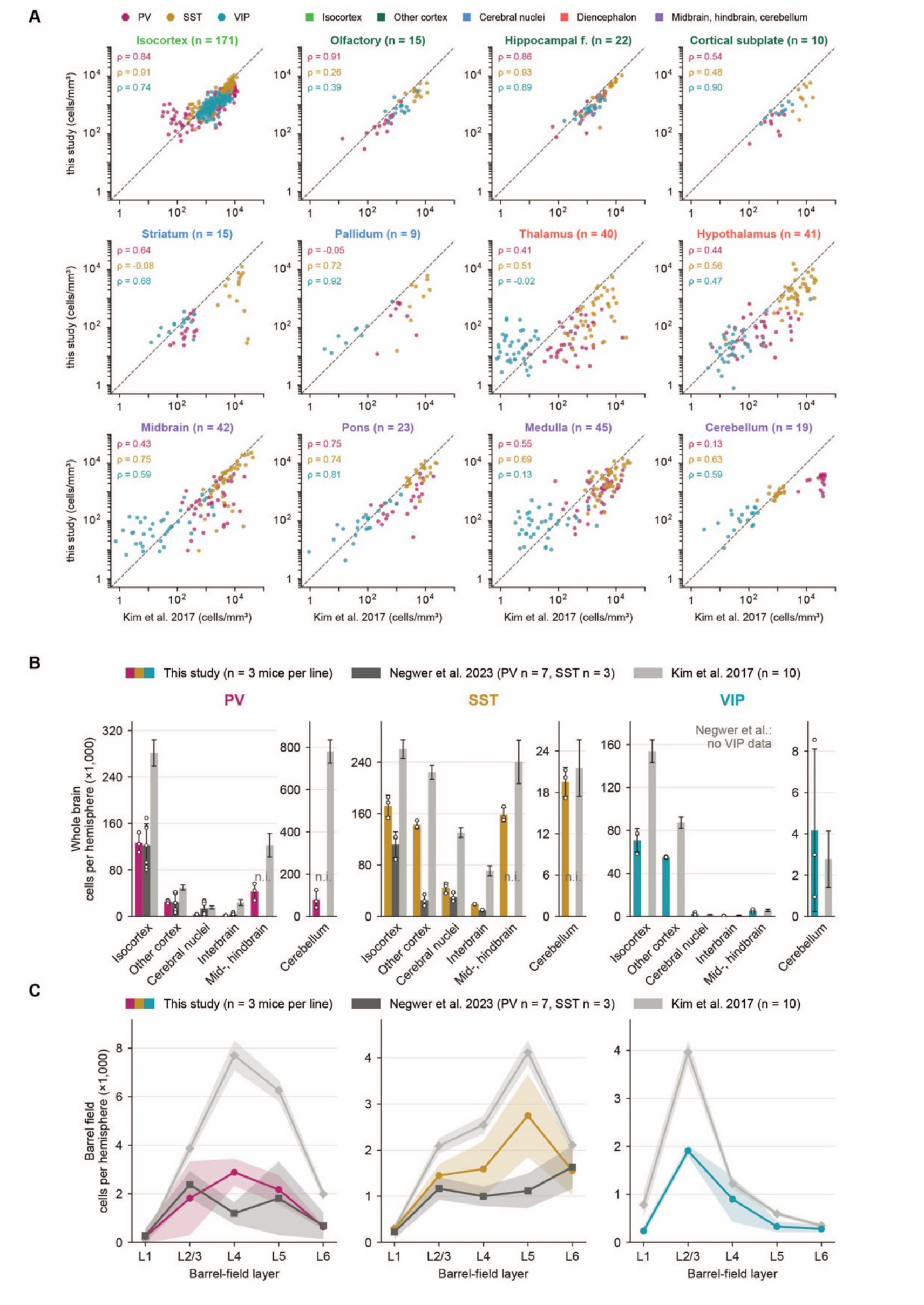
Comparison of inhibitory cell densities with published datasets. **A** Cell density in each brain region in this study against Kim et al. (2017), with one panel per major brain division (n, regions in the division; title colours, the division groups used in B). PV-Cre (magenta), SST-Cre (yellow) and VIP-Cre (blue) mice crossed with LSL-ntdTomato Cre-reporter mice. **B** Number of cells per hemisphere in groups of brain divisions, in this study, in Negwer et al. (2023; dark grey; PV n = 7, SST n = 3 hemispheres) and in Kim et al. (2017; light grey; n = 10). Bars, mean ± SD; dots, mice (this study, mean of both hemispheres) or hemispheres (Negwer et al.). Negwer et al. (2023) imaged only the fore- and midbrain (n.i., not imaged) and give no VIP data. Kim et al. (2017) report densities, which were multiplied by the mean volume of the same region per hemisphere in this study. **C** Number of cells per hemisphere in each layer of the barrel field. Lines and shading, mean ± SD. In this study, only hemispheres without local loss of labelling were used (PV 4, SST 6, VIP 4 hemispheres; STAR Methods), averaged within each mouse.

**Figure S6.**
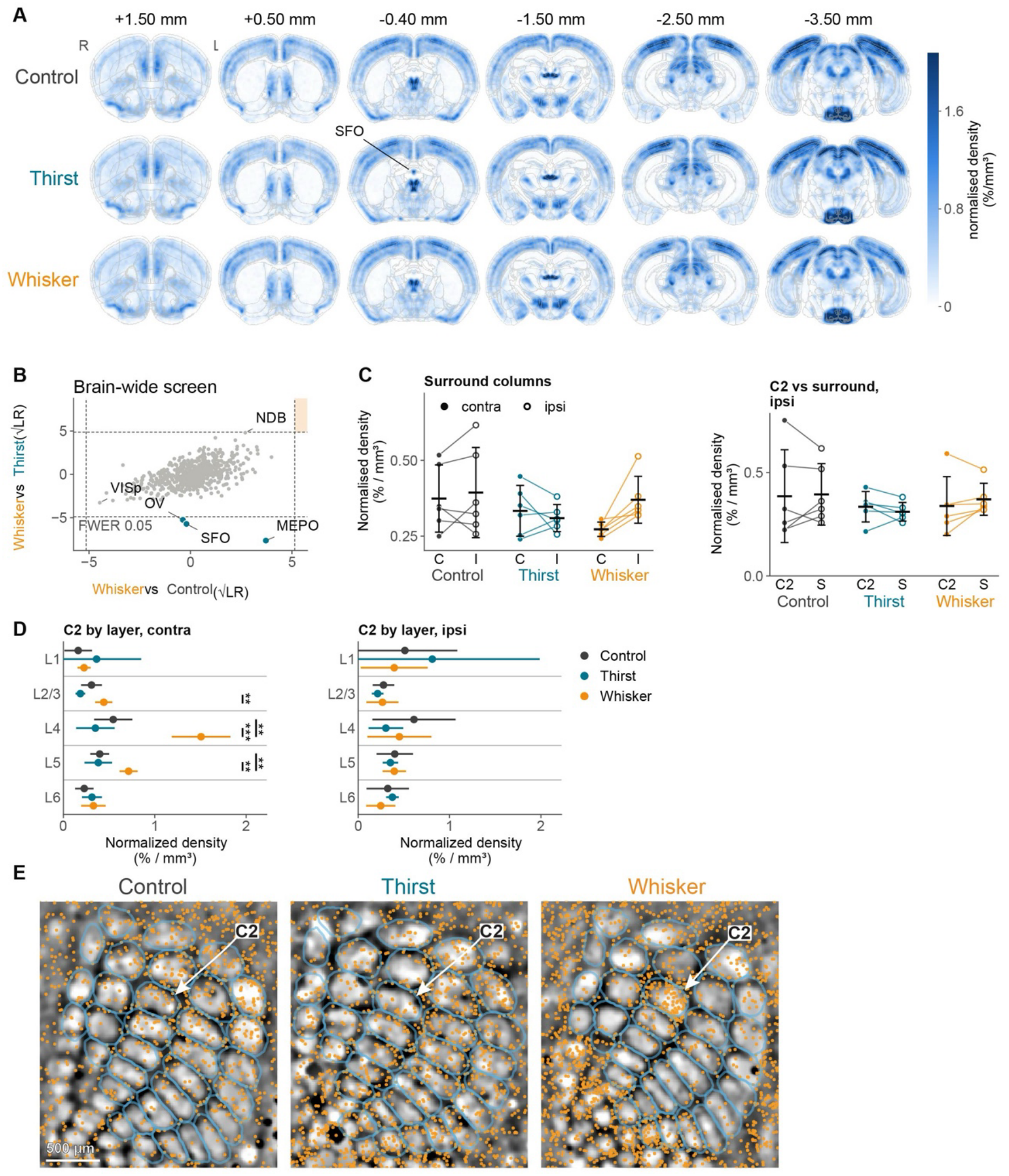
c-Fos across the brain and within the barrel field. **A** Group-mean normalized c-Fos density in six coronal sections from bregma +1.50 to −3.50 mm, anterior to posterior. One row per group **B** Brain-wide screen as in Figure 7D, comparing Whisker with the other two groups. Each dot is one region, plotted by its signed root likelihood-ratio statistic for Whisker vs Control (x) and Whisker vs Thirst (y). **C** Normalized density in the barrel columns from the barrel registration of each hemisphere (n = 6 mice per group); mean ± 95% CI. *Left*, The eight columns surrounding C2, contra (C) vs ipsi (I). Mixed ANOVA, group × hemisphere p = 0.034, but no follow-up test survives correction (smallest, Whisker contra vs ipsi, p = 0.13; Holm over 7 as in Figure 7J). *Right*, Ipsilateral C2 vs the eight surrounding columns (S). No group differs (group × column p = 0.45; paired t-test, all p = 0.91, Holm-corrected). **D** Normalized density in the C2 column by layer, contralateral (left) and ipsilateral (right); mean ± 95% CI, n = 6 mice per group. The L4/L5 border is the bottom of the barrels, detected in each brain’s autofluorescence. Stars beside Control or Thirst mark Whisker vs that group (Welch t-test, Holm-corrected over the 10 tests of each side). Contralateral: Whisker is higher than Control and Thirst in L4 (p = 0.001 and p = 0.0004) and L5 (p = 0.002 and p = 0.007), and higher than Thirst in L2/3 (p = 0.002). Ipsilateral: no differences (all p = 1). **E** Flattened contralateral barrel field of one example mouse per group. The autofluorescence image at the level of L4 is shown with the registered barrel outlines (blue) and the c-Fos+ cells in L4 (orange).

## Notes

### Competing Interest Statement

The authors have declared no competing interest.

